# AlphaFold Confidence Metrics Differentiate Homogeneous and Heterogeneous Dynamic and Multivalent Protein Complexes

**DOI:** 10.64898/2026.12.02.770905

**Authors:** Douglas R. Walker, Azadeh Zare, Juan M. Vanegas, Elisar J. Barbar

## Abstract

The scope of AlphaFold applications continues to expand as efforts increasingly focus on identifying the physical and biological information that can be reliably extracted from its predictions. A particularly challenging problem is the characterization of ensembles of protein complexes involving intrinsically disordered regions, and the conformational heterogeneity underlying their biological function. Here, we demonstrate that AlphaFold can generate actionable insights into protein-protein interactions and ensemble behavior through systematic analysis of its predicted aligned error (PAE) values which measures confidence in predicted amino acid pairwise aligned positions. By tracking PAE values across an in-silico titration of two multivalent interacting proteins, we find that high-confidence predictions are maintained for binders forming homogeneous complexes, whereas confidences scale with complex size differently for heterogeneous binders than for non-binders. These results indicate that signatures of conformational heterogeneity are encoded in AlphaFold’s confidence metrics, even when they are not readily apparent from the predicted structures themselves. Our findings establish a framework for leveraging AlphaFold confidence estimates to formulate testable hypotheses about the heterogeneity of protein-protein interaction ensembles and highlight the broader application of AlphaFold-derived metrics for investigating dynamic and multivalent protein interactions.

## INTRODUCTION

Having already earned over fifty thousand citations and a Nobel Prize, no one can argue that AlphaFold^1–4^ has not had a major impact on the investigations of protein structure. AlphaFold has made it trivial to hypothesize the structure of a protein of interest and aid development of experiments on such proteins. A number of reports have shown that it performs quite well, even on structures that were well outside the training data^5–9^. However, numerous studies illustrate that AlphaFold predictions can be confidently wrong^10–14^, emphasizing the care that must be taken when considering AlphaFold predictions. Interestingly, since its introduction, a lot of effort has explored the area between success and failure and a robust literature has evolved around pushing its limits and answering the questions, “Can we improve AlphaFold?” and “What information can reliably be extracted from AlphaFold-like predictions in applications to protein folding and interactions?”.

Illustrating the generality of the approach to designing a protein structure prediction algorithm and probing into different realms of interest, multiple groups have built their own AlphaFold-like algorithms^8,15–21^. ColabFold sped up the calculations involved in AlphaFold making it “Accessible to All” and increasing its capacity for high-throughput application^22^. AlphaFold and RosettaFold have probed interactomes and shed light on previously unknown protein interactions^15,23^. AF-CALVADOS combines information from AlphaFold with molecular dynamics to automate the classification of folded regions^24^. EvoBind can design peptides for binding to protein interfaces^25^. A new aggregate confidence metric, ipSAE fixes the problems associated with the ipTM score and alleviates the need to run predictions on shorter sequence to achieve confident interaction scores^26^. AlphaFold can be used to predict atypical binding motifs, distinguish non-binding peptides from binding peptides, rank the affinities thereof, and even predict the location of SLiMs^25,27–31^. AlphaFold also predicts structures of protein complexes involving intrinsically disordered proteins with high accuracy^32^, which is surprising due to the established perspective that it is unreliable when predicting disordered domains^33–35^. Additionally, several groups have concluded that AlphaFold learned an energy function from its training^8,31,36–38^.

A particularly intriguing aspect of AlphaFold is that its outputs include not only structural models but also confidence estimates. Among these, the predicted aligned error (PAE) provides a residue-pair-specific measure of confidence in relative positioning within a predicted structure. Although PAE is commonly used to assess model reliability, growing evidence suggests that AlphaFold confidence metrics encode information extending beyond simple prediction quality and reflect underlying features of protein interactions and conformational variability^39–41^. Determining the extent to which such information can be extracted remains an open challenge.

This challenge is especially relevant for protein assemblies and protein-protein interactions, particularly those involving intrinsically disordered proteins (IDPs) and intrinsically disordered regions (IDRs). Unlike folded protein complexes that can often be described by a single dominant conformation, many IDP-mediated interactions populate ensembles of interconverting states that differ in stoichiometry, geometry, and occupancy. The resulting conformational heterogeneity is critical for biological function but remains difficult to characterize experimentally and is not explicitly addressed by structure prediction methods optimized for single, low-energy conformations.

A key open question is therefore whether AlphaFold predictions contain information that can distinguish interactions that form relatively homogeneous well-defined assemblies from those that form heterogeneous, dynamic ensembles. The available literature is currently mixed on whether or not this is a likely outcome with evidence that AlphaFold struggles with nonideal situations such as single amino acid mutations^42^ and proteins which fold-switch^43,44^ weighed against findings that AlphaFold can predict complex stoichiometry^45^, that pLDDT may reflect disorder^33–35^ or flexibility^39,40^, or that the distribution of distances in AlphaFold predictions can describe molecular motions^41^. Distinct works have alternatively described the state of the field as having reached “the single-structure frontier”^46^ and others exploring ways to provoke AlphaFold to produce protein ensembles rather than just structures^47,48^. Whether or not it is capable of reproducibly generating such ensembles, if AlphaFold predictions indeed contain information and it could be extracted, it would provide a practical means of generating hypotheses about ensemble behavior which are otherwise difficult to access experimentally or computationally.

The biological importance of this distinction is illustrated by several well-characterized systems. The interaction between the hub protein LC8 and its transcription factor ASCIZ forms a heterogeneous ensemble comprising multiple occupancy states in dynamic equilibrium (Figure 1a,b). This heterogeneity enables ASCIZ to serve as a rheostat for LC8 expression, driving up transcription when LC8 concentrations are too low and turning down transcription when LC8 levels are sufficient^49^. In contrast, other systems achieve their function through comparatively homogeneous and cooperative assembly behavior. Hemoglobin provides a classic example, with cooperative oxygen binding emerging from a highly coordinated assembly mechanism^50^. Likewise, the interaction between LC8 and the architectural bridging protein, KANK1, produces cooperative rod-like assemblies with a well-defined pattern of LC8 occupancy^51^ (Figure 1c,d). These structures are proposed to provide mechanical organization to otherwise disordered regions and facilitate intracellular bridging of distant complexes.

**Figure 1.**
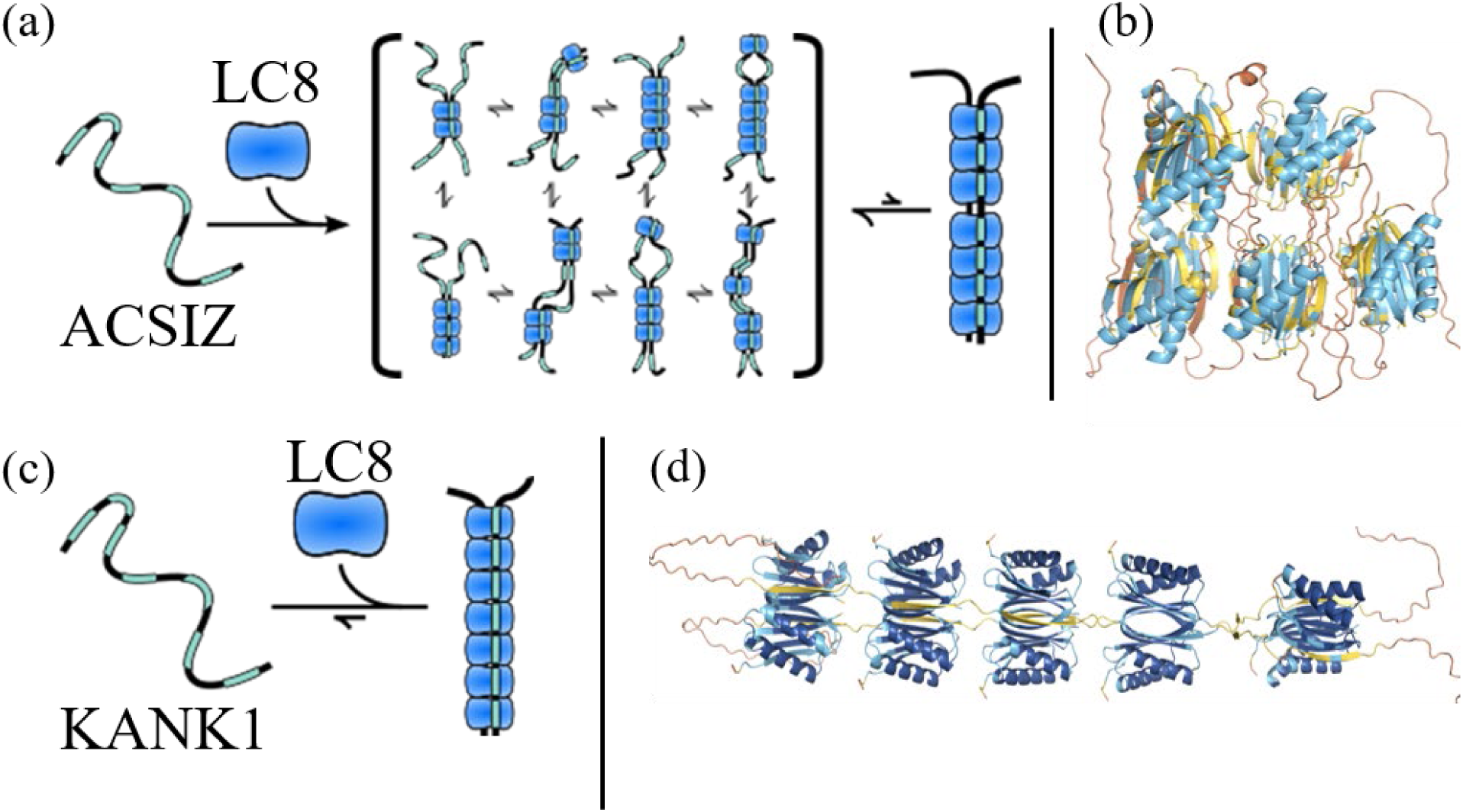
Multivalent LC8 complexes exhibit varied assembly behavior corresponding to distinct functions. (a) The LC8/ASCIZ complex exists as a heterogeneous ensemble of competing states which enables sensation of LC8 concentration and subsequent regulation thereof. (b) The AlphaFold prediction of ASCIZ LBD with 5 LC8 dimers produces a structure with low confidence in ASCIZ and lower confidence for LC8 structures than when LC8 is predicted as a lone dimer. (c) KANK1 binds to LC8 multivalently and cooperatively, driving the assembly to a single state, the fully occupied, rigid rod. (d) The AlphaFold prediction of KANK1 with 5 LC8 dimers results in an elongated rod structure with high confidence in the LC8 dimer structures and good confidence in KANK1 at sites of LC8 interaction.

Regardless of the function of ensembles on either side of the homogeneous/heterogeneous spectrum, biology has specifically engineered these different features in different circumstances. Therefore, it will be a boon to research to understand whether and how AlphaFold could predict the ensemble behavior of protein-protein interactions and what insights could be drawn for informing experimental design and hypotheses as to function.

Building on our previous work which established AlphaFold’s utility for predicting LC8 binding motifs using short peptide segments^31^, in this work, we test the hypothesis that AlphaFold confidence metrics can be repurposed to interrogate ensemble-level behavior in protein–protein interactions. We perform multivalent AlphaFold titrations investigating the interactions between LC8 and various intrinsically disordered proteins including KANK1, a multivalent homogeneous binder, ASCIZ, a multivalent heterogeneous binder, and α-synuclein a non-binding protein.

Additional examples of each classification were characterized as well. By systematically extracting and analyzing PAE values across these titrations, we show that distinct and reproducible patterns emerge that correlate with homogeneous binding, heterogeneous ensemble formation, or absence of stable interaction.

Our results demonstrate that AlphaFold confidence landscapes contain actionable physical information beyond static structural predictions. This approach provides a computational framework for predicting sites of interactions and ensemble behavior in protein assemblies and offers a new way to leverage AlphaFold to generate experimentally testable hypotheses about the functional organization of multivalent protein interactions.

## METHODS

### Preparation of protein constructs for AlphaFold (ColabFold) titrations

For this work, protein constructs, rather than full-length proteins, were utilized in titration analyses. Practical computational limits constrained the size of individual predictions; in our computing environment, the largest tractable systems consisted of a partner protein of ∼130 amino acids in length combined with eight LC8 dimers. To investigate longer LC8 binding-domains, sequences were parsed into multiple overlapping subsequences that could be analyzed independently. This strategy enabled characterization of the behavior of LC8 binding across a large extended region. FASTA files suitable for ColabFold prediction were generated by listing two copies of each protein construct and the appropriate number of LC8 sequences for each titration point. The 3D structures were predicted with a local installation of ColabFold on a university server. For each protein construct, a series of independent predictions was generated in which the client protein sequence remained the same in each prediction while the number of LC8 dimers from one prediction to the next. We herein call these in-silico titrations, AlphaFold titrations.

### Identification of the predicted binding region

Python scripts described previously^31^ were used to analyze the structures found in each output folder and compile the resulting data. Briefly, scripts use the *.fasta* sequence files, the *.pdb* structure files, and the *.json* score files to identify regions of the client protein located in the LC8-binding groove of the predicted structures. Distances between Cα atoms were calculated, and residues were considered to be in contact when located less than 5 Å from LC8.

After identification of predicted contacts, the scripts extracted uncertainty metrics from the *.json* files, including the Confidence Score, pLDDT (predicted Local Distance Difference Test) values, and pAE (predicted Aligned Error) values. The Confidence Score is a convolution of the whole structure pTM (predicted Template Modeling) and ipTM (interfacial predicted Template Moldeling) values. The ipTM score mainly describes confidence in the interfaces between the protein chains. The pTM score describes confidence in the overall predicted complex. In AlphaFold-Multimer, the Confidence Score is calculated by weighing the ipTM score at 80% and the pTM score at 20%.

The script also extracted the average pLDDT value for the predicted binding region. The pLDDT metric reflects AlphaFold’s confidence in the local position and structure of each residue, with higher values indicating greater confidence in the prediction. PAE values were also extracted. PAE reports AlphaFold’s expected error in the relative positions of two residues with lower PAE values corresponding to greater confidence in their predicted spatial relationship. Importantly, PAE values are not symmetric but depend on the residue used as the alignment reference when estimating the positional error in the other. Generally, PAE values are lower when alignment is performed on a residue within a structured domain than when alignment is performed on the residue within an unstructured domain.

The average PAE from the LC8-binding groove to the bound client sequence (PAE LtoP) and from the bound client sequence to the LC8-binding groove (PAE PtoL) were each calculated. Additionally, the average PAE across the interface between the two LC8 protomers in each LC8 dimer was calculated. This metric provides a measure of AlphaFold’s confidence in the predicted LC8 dimer itself. These were the same confidence metrics used in previous work^31^.

### Analysis of AlphaFold titrations

The scripts generated separate analysis for each predicted structure and then compiled these results for each set of structures. The resulting confidence metrics were organized into summary tables. From each titration, the best structure was selected for further analysis. Pertinent metrics were then averaged for each LC8 binding groove present in the model and its associated binding region on the partner protein. The extracted confidence values were compared across the AlphaFold titration series. For each partner, the number of LC8 dimers was plotted against the corresponding AlphaFold confidence metric. Separate analyses were performed using the overall Confidence Score, the average pLDDT of the binding region, LtoP PAE, and LC8 dimer-interface PAE. These plots were used to evaluate how predicted confidence changed as the number of LC8 dimers in the model increased. For predicted structures in which the partner was not bound at any site to any LC8 dimer, no confidence metrics could be extracted because no interaction was predicted. For these titration points, nonsense values for each metric were plotted to aid visualizing the poor prediction. For Confidence Score -0.1 was used as the nonsense value, for pLDDT -1 was used, for LtoP PAE 33 was used, and for Dimer PAE 22.5 was used for the sake of visibility.

### Analysis of LC8 placement

A separate script *LC8_contacts.py* was used to analyze the positions of LC8 dimers along the client protein. The script searched the selected directory and its subdirectories for PDB files. Each readable PDB structure was analyzed independently.

The script read only Cα atoms from each structure. Chains A and B were designated as the client protein chains and the remaining chains were designated as LC8 chains. The script searched every LC8 chain for glycine residue 63, called LC8 G63. G63 was used as a reference point as the anchor of the LC8 motif positions close to this residue. For every residue in client chains A and B, the script measured the distance between the client Cα atom and the Cα atom of G63 from each LC8 chain. The minimum distance across all LC8 chains was stored for each client residue and the corresponding LC8 chain was recorded. A client residue was considered as contacting LC8 when its minimum distance to any LC8 G63 was less than 5 Å.

The contact percentage was calculated for each client residue as the fraction of analyzed structures in which that residue contacted LC8. The contact percentage was calculated separately for client chains A and B and were then averaged. The script saved the calculated distances, contact assignments, and summary statistics as CSV files and generated corresponding plots. These contact plots were used to visualize regions along the client protein most frequently occupied by LC8 and assess how LC8 placement changed as additional LC8 dimers were included in the AlphaFold predictions.

### Code Availability

Titrations of confidence metrics and the LC8 placement were plotted using master_plotter.py and LC8_contacts.py, respectively. These scripts are available in the GitHub repository https://github.com/DouglasRWalker/LC8_Multivalency_by_AF. Scripts used from the previous study^31^, at https://github.com/DouglasRWalker/AlphaFold_BindingPrediction

## RESULTS

### AlphaFold titrations distinguish homogeneous from heterogeneous binding partners

Comparison of Human KANK1^51^ and Drosophila ASCIZ^49,52–56^ binding to LC8 provide an ideal case for evaluating whether AlphaFold can distinguish homogeneous and heterogeneous multivalent protein assemblies. Fragments chosen from each protein contain seven LC8-binding motifs, yet they reside at opposite ends of the assembly spectrum. KANK1 binds multiple LC8 dimers cooperatively, forming a rod-like complex for which experimental observations are dominated by the unbound and the fully occupied states, consistent with a highly homogeneous assembly (Figure 1c). In contrast, the LC8-binding domain of ASCIZ exhibits a convoluted binding mechanism involving both positive and negative cooperativity, resulting in a dynamic equilibrium between numerous partially occupied states, emblematic of a compositionally and conformationally heterogeneous ensemble (Figure 1a).

To investigate whether AlphaFold captures signatures of these distinct complexation behaviors, we performed multivalent AlphaFold titrations on the seven-site LC8-binding segment of KANK1 (residues 595-720), the seven-site LC8-binding domain of Drosophila ASCIZ (residues 241-388), and several non-binding control proteins. These titrations enabled systematic analysis of AlphaFold confidence metrics across a broad range of binding-site occupancies. Additional proteins containing three to four LC8-binding sites were analyzed to evaluate whether the observed behaviors extend beyond these benchmarks.

Figure 2 shows the AlphaFold Confidence Scores obtained from these multivalent titration analyses. The Confidence Score is a mathematical convolution of the predicted Template Modeling (pTM) and interfacial predicted Template Modeling (ipTM) scores, weighed 20% and 80%, respectively. These values are metrics intended to characterize the confidence of a predicted structure, with ipTM specifically interrogating the interface between multiple proteins in a Multimer prediction. Although the overall confidence decreases with increasing complex size, the magnitude of this decrease depends on the type of assembly formed. Proteins which form homogeneous complexes maintain relatively high confidence across the titration series, whereas heterogeneous complexes exhibit a more pronounced loss in confidence. Moreover, the confidence profiles of heterogeneous binders closely resemble those of nonbinding proteins, suggesting that global confidence measures alone are insufficient to distinguish heterogeneous complex formation from the absence of binding. These trends hold for both sets of partner proteins containing three to four LC8 binding sites (Figure 2, left) and higher-valency partners containing seven sites.

**Figure 2.**
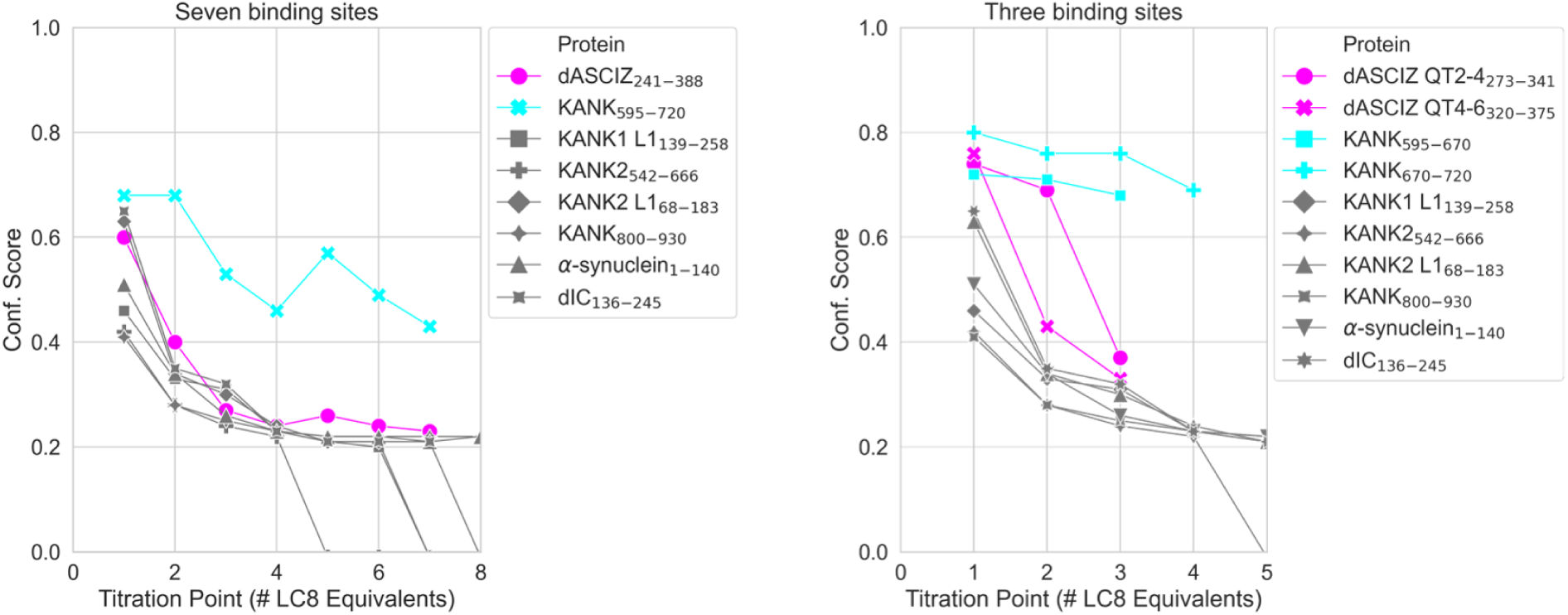
Confidence Score (0.8*ipTM + 0.2*pTM) resolves homogeneous from heterogeneous binders. Plots of the overall Confidence Score across titrations of homogeneous binders (cyan), heterogeneous binders (magenta), and non-binders (grey) with seven binding sites (left) and three or four binding sites (right).

Figure 3 shows the results of the titrations from the perspective of the predicted Local Distance Difference Test (pLDDT) metric, which is a per-residue measure that reports on AlphaFold’s confidence in the local structure. Despite reporting on local residue-level confidence rather than the global model confidence, pLDDT reveals the same pattern observed for the Confidence Score. Specifically, pLDDT values at the LC8-binding motif differentiate homogeneous binders from heterogeneous binders and non-binders, while providing little discrimination between the latter two classes. Curiously, the degree of separation observed for pLDDT is weaker than that obtained using the “Confidence Score” indicating that pLDDT is a comparatively less informative metric for distinguishing among these modes of assembly. Given that low pLDDT values tend to correspond well with disordered regions^57^, it could be that the observed weakness in the metric is related to the intrinsic disorder of each of the investigated partner sequences.

**Figure 3.**
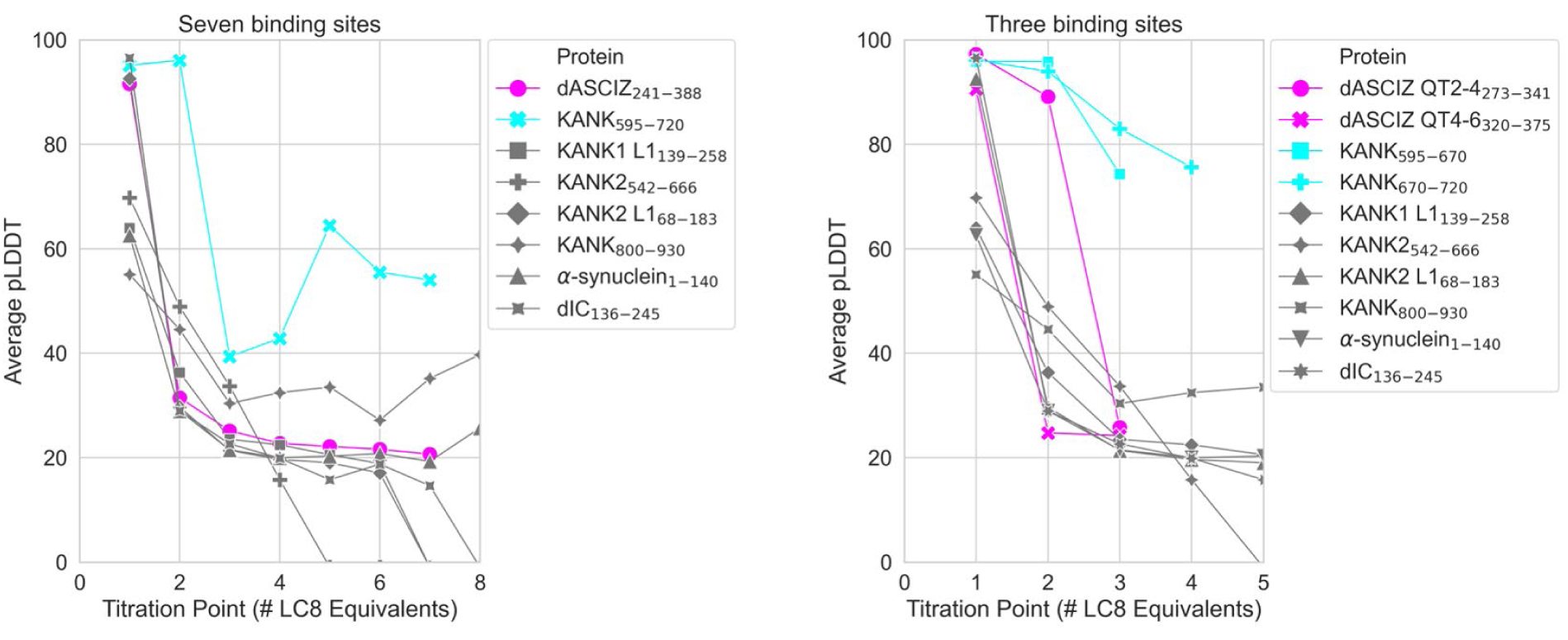
Average pLDDT scores across the bound motif do not well separate complexes of different assembly behaviors. Plots of the residue average pLDDT of the bound motifs across titrations of homogeneous binders (cyan), heterogeneous binders (magenta), and non-binders (grey) with seven binding sites (left) and three or four binding sites (right).

To introduce PAE scores, Figure 4a illustrates a heatmap of the complete two dimensional inter-residue PAE matric generated by AlphaFold for KANK_595-720_ bound to a single LC8 dimer. Because PAE reports uncertainty in the relative positions of residues, the units of the colormap are in angstroms (Å), with lower values indicating greater confidence in the predicted inter-residue alignments. Solid black horizontal and vertical lines illustrate the boundaries between each polypeptide chain. Consequently, the diagonal blocks show intra-protein inter-residue PAEs reporting the confidence of residue alignments within a single protein chain. Notably inter-residue errors directly on the diagonal are necessarily 0 Å, because regardless, each residue will always perfectly align to itself. In contrast, off-diagonal blocks show inter-chain PAEs, reporting the confidence of the relative positioning of residues between interacting proteins.

**Figure 4.**
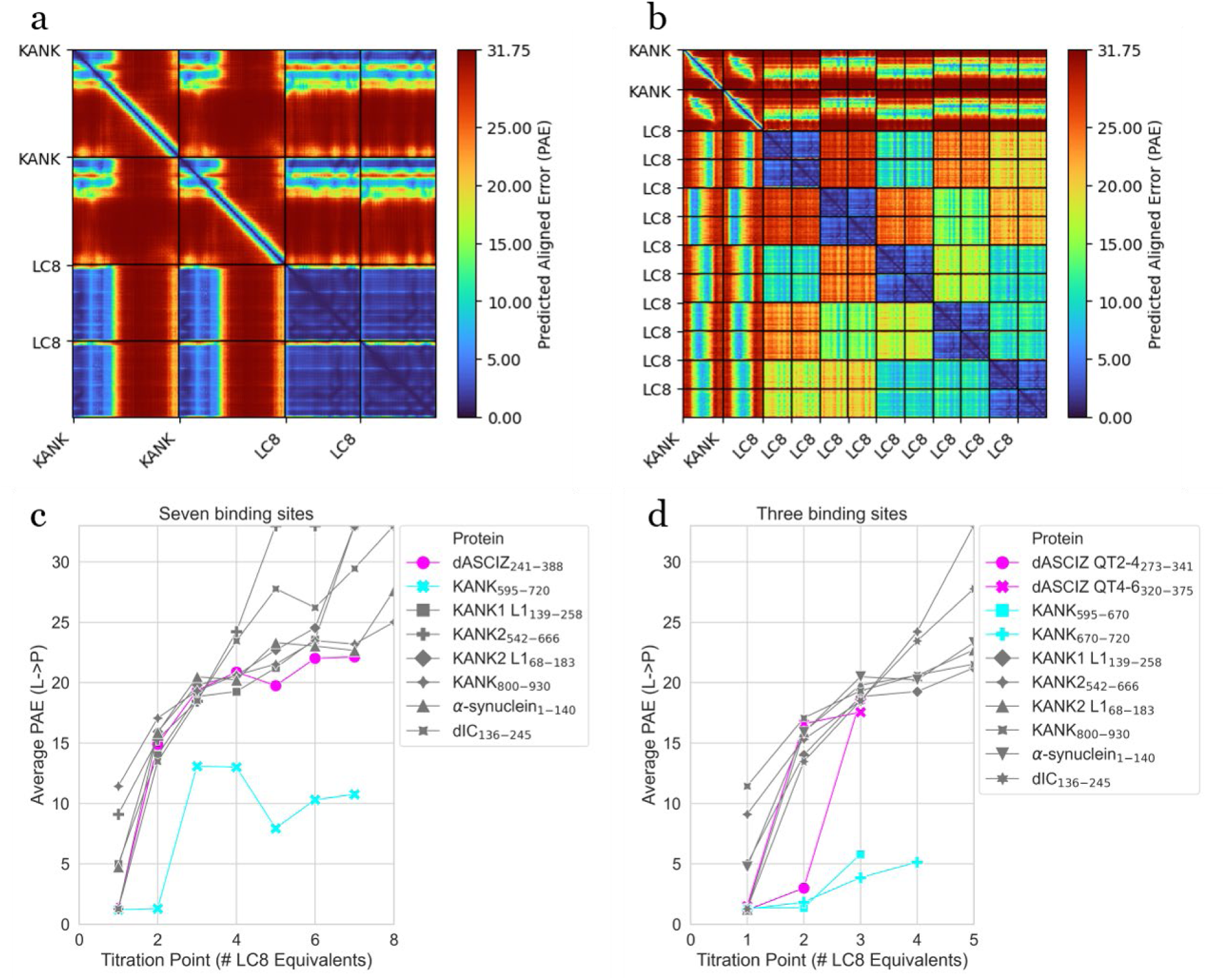
PAE values of bound motifs distinguish homogeneous from heterogeneous LC8 binders. PAE heatmaps are shown for KANK_595-720_ in complex with (a) one LC8 dimer and (b) five LC8 dimers. PAE values are reported as distances, with lower values (blue) indicating highest confidence in the predicted relative positions of residues and higher values (red) indicating the least confident. Regions of low PAE in the off-diagonal LC8-KANK cross-sections correspond to predicted interaction sites. The warmer colors observed at the fifth titration point reflect the reduced confidence associated with the larger prediction. To quantify these interactions, PAE values were extracted from the interaction sites and averaged for each LC8-bound motif for each titration point. Average LC8-motif PAE values for multivalent partners which bind (c) seven LC8 dimers and (d) three or four LC8 dimers show clear separation between homogeneous from heterogeneous binders. Plots show motif-specific average PAE values of the motifs with the pertinent LC8 across titrations of homogeneous binders (cyan), heterogeneous binders (magenta), and non-binders (grey).

It is worth mentioning that PAE values are not symmetric across the diagonal as illustrated by the differences between the top and left blocks of the heatmap in Figure 4a. This asymmetry arises because PAE is calculated relative to an alignment frame. Aligning on a veritable rock like LC8 inevitably leads to a substantially lower variation than alignment on an intrinsically disordered SLiM even when that motif adopts a beta strand conformation upon binding.

Figure 4b shows the PAE heatmap for KANK_595-720_ predicted in complex with five LC8 dimers. The warmer colors across the interacting regions of the heatmap reflect the increase in uncertainty associated with modeling a substantially larger assembly. Nevertheless, the locations of the individual LC8/KANK interactions remain clear in both the left-most columns, which report the uncertainty in the position of the motifs when aligned on LC8s, and the top-most rows, which report the uncertainty in the positions of the LC8s when aligned on the motifs. By extracting PAE values from each site of interaction and averaging them for all sites of interaction, it is possible to generate plots analogous to those in Figures 2 and 3, but based on PAEs at the binding sites. As shown in Figures 4c,d, these averaged motif PAEs effectively distinguish homogeneous binders from heterogeneous binders, although they do not clearly separate heterogeneous binders from non-binders.

### AlphaFold titrations distinguish heterogeneous partners from non-binders

Closer inspection of Figures 2-4 reveals that each metric examined begins to plateau at higher titration points, corresponding to progressively lower-confidence predictions. This behavior is not unexpected as all three metrics are bounded: Confidence Score ranges from 0 to 1, pLDDT from 0 to 100, and PAE from 0 to 31.75 Å. The limited dynamic range at high titration points suggests that these metrics may have insufficient sensitivity to differentiate between the heterogeneous binders and non-binders. Nevertheless, further inspection of the PAE heatmaps in Figure 4 revealed one region which retains better confidence at high titration points. Specifically, the PAE values across the LC8 dimer interface remain relatively low as the titration progresses. In the first titration point (Figure 4a) this region is mostly navy, indicating high confidence whereas in the fifth titration point it is lighter shades of blue despite the overall increase in uncertainty. Because confidence at the LC8 dimer interface is comparatively resistant to the loss of certainty associated with larger assemblies, this region thus emerges as a promising candidate for use as a metric in our analysis.

To evaluate this possibility, we extracted PAE values across every LC8 dimer interface in each prediction, averaged them, and plotted the resulting values as a function of titration point (Figure 5). As expected, the broader dynamic range of uncertainties at the LC8 dimer interface results in a more linear relationship between titration point and prediction confidence. Importantly, this metric does distinguish heterogeneous binders from non-binders for both the smaller and larger multivalent clients. Homogeneous binders trend near a minimal PAE value across the titration series. Although heterogeneous binders deviate from this base line at higher titration points, they remain clearly separated from the broad distribution of nonbinders.

**Figure 5.**
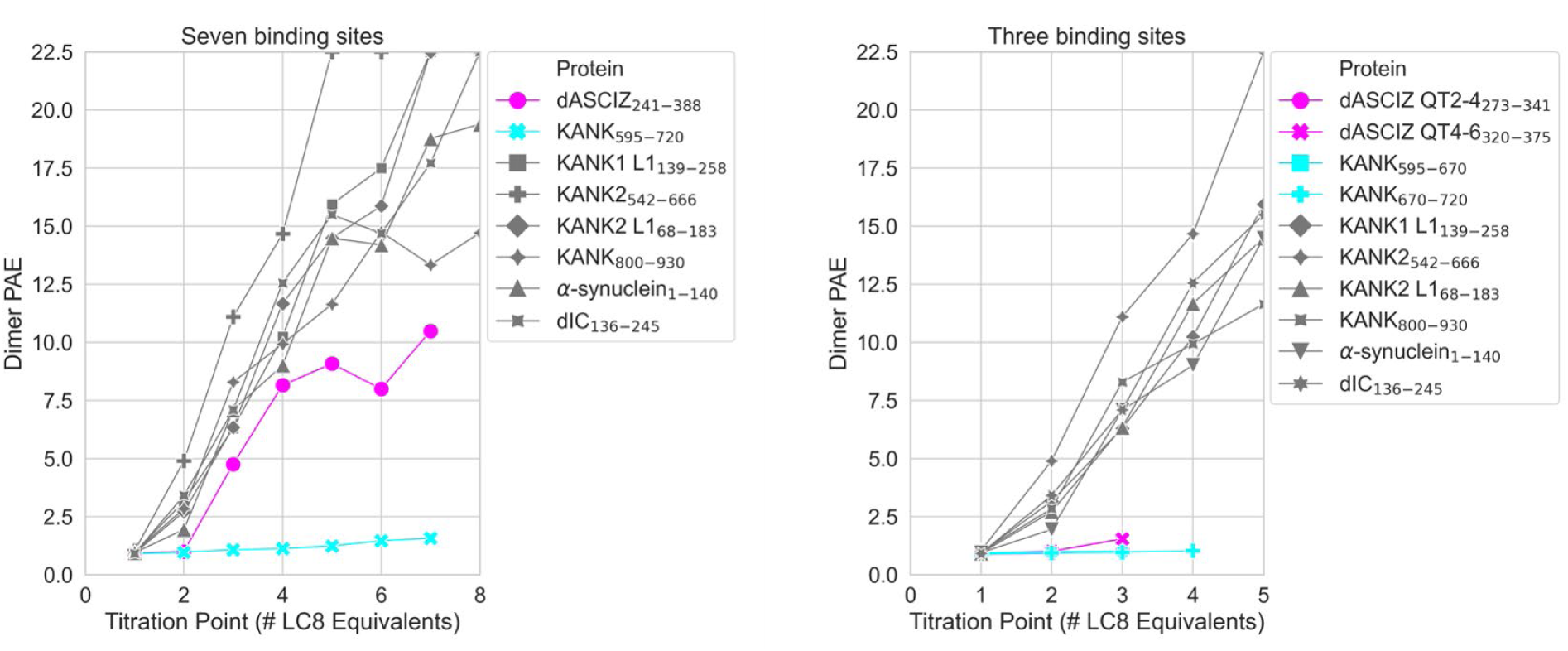
Average PAE values across the LC8 dimer interface separate complexes of all three different types, homogeneous binders, heterogeneous binders, and non-binders. Plots of the average PAEs of the LC8 dimer interfaces across titrations of homogeneous binders (cyan), heterogeneous binders (magenta), and non-binders (grey).

A complementary interrogator of AlphaFold confidence is consistency in the placement of each LC8 dimer along a partner strand across the ensemble of predictions. To investigate this propensity, we extracted Cα coordinates from each predicted structure and measured the distances between each amino acid in the investigated partner strand and the nearest LC8 binding groove, represented by residue G63. Residues located within 5 Å of G63 were classified as occupying an LC8 binding site, and the fraction of structures satisfying this criterion were calculated at each titration point. As shown in Figure 6, the resultant occupancy profiles exhibit different behavior for each class of binding partner. Homogeneous binders display consistently high occupancy at predicted LC8 binding sites throughout the entire titration series. Heterogeneous binders similarly exhibit reproducible occupancy of LC8 at LC8 binding sites, but with lower frequencies than observed for homogeneous binders. In contrast, non-binders show very low occupancy proportions at any given site along the partner strand typically limited to earlier titration points. At higher titration points, occupancy across the partner sequence is very low or absent. Supplemental Figures S1-10 present the LC8 occupancies of the remaining nine titrations analyzed in Figures 2-5, and show the same qualitative trends, supporting the robustness of this approach for distinguishing homogeneous biners, heterogeneous binders, and non-binders.

**Figure 6.**
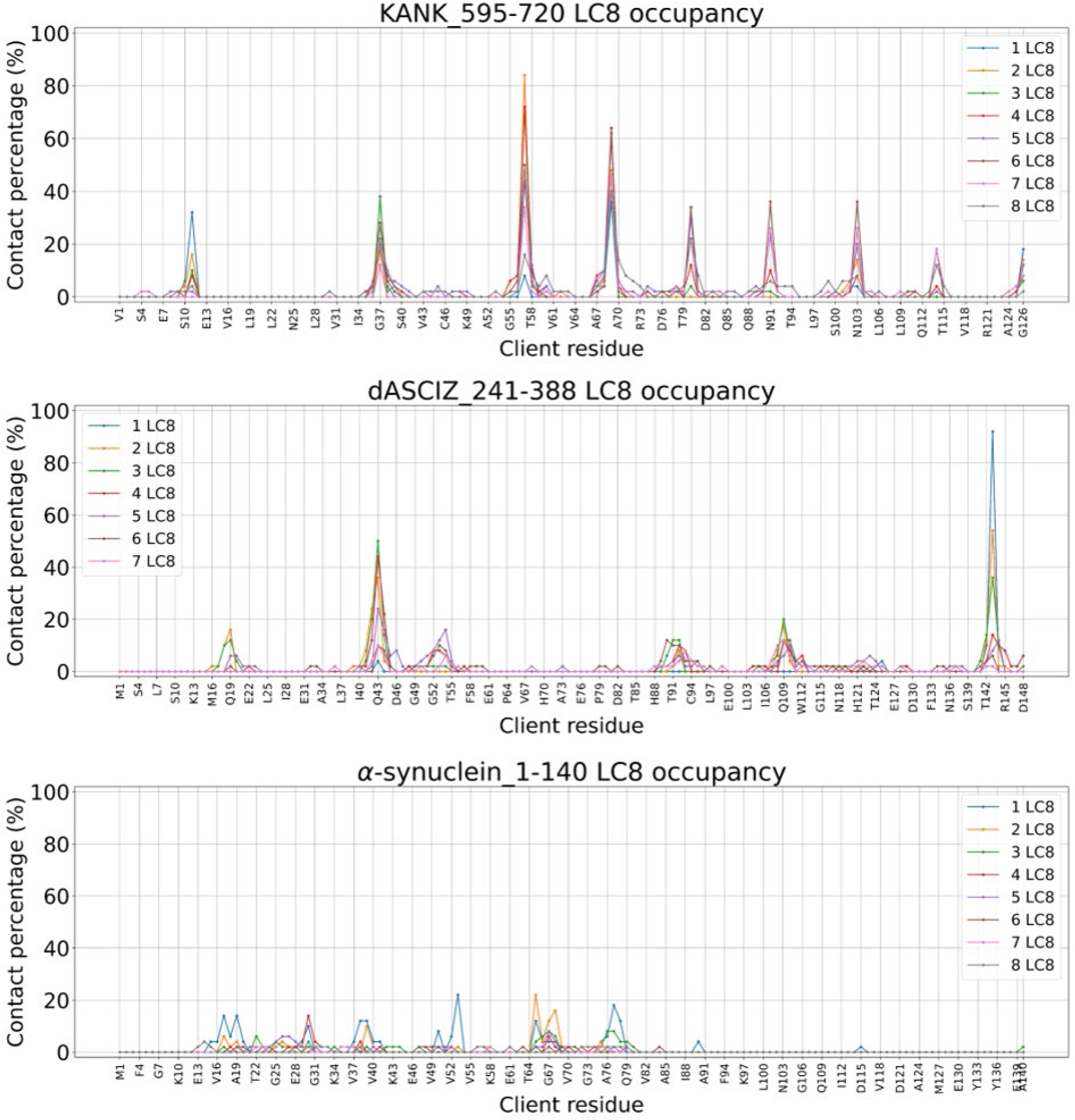
AlphaFold consistently places LC8 dimers at LC8 binding sites for either type of binder, but randomly for non-binders. Plots of the proportion of structures predicted at each titration point for which a given residue is located spatially within 5 Å of residue G63 of any LC8. KANK_595-720_ represents the homogeneous binders, dASCIZ_241-388_ represents the heterogeneous binders, and α-synuclein represents the non-binders.

### Consistency across the “-geneity” spectrum of binders

To assess these trends beyond the analysis of only the most extreme known LC8 binding partners, we assembled a set of proteins for which multivalent assembly behavior with LC8 has been characterized, but to a lesser degree than ASCIZ and KANK1. Analysis of these additional partners is plotted in Figure 7 alongside KANK1, ASCIZ, and α-synuclein for comparison.

**Figure 7.**
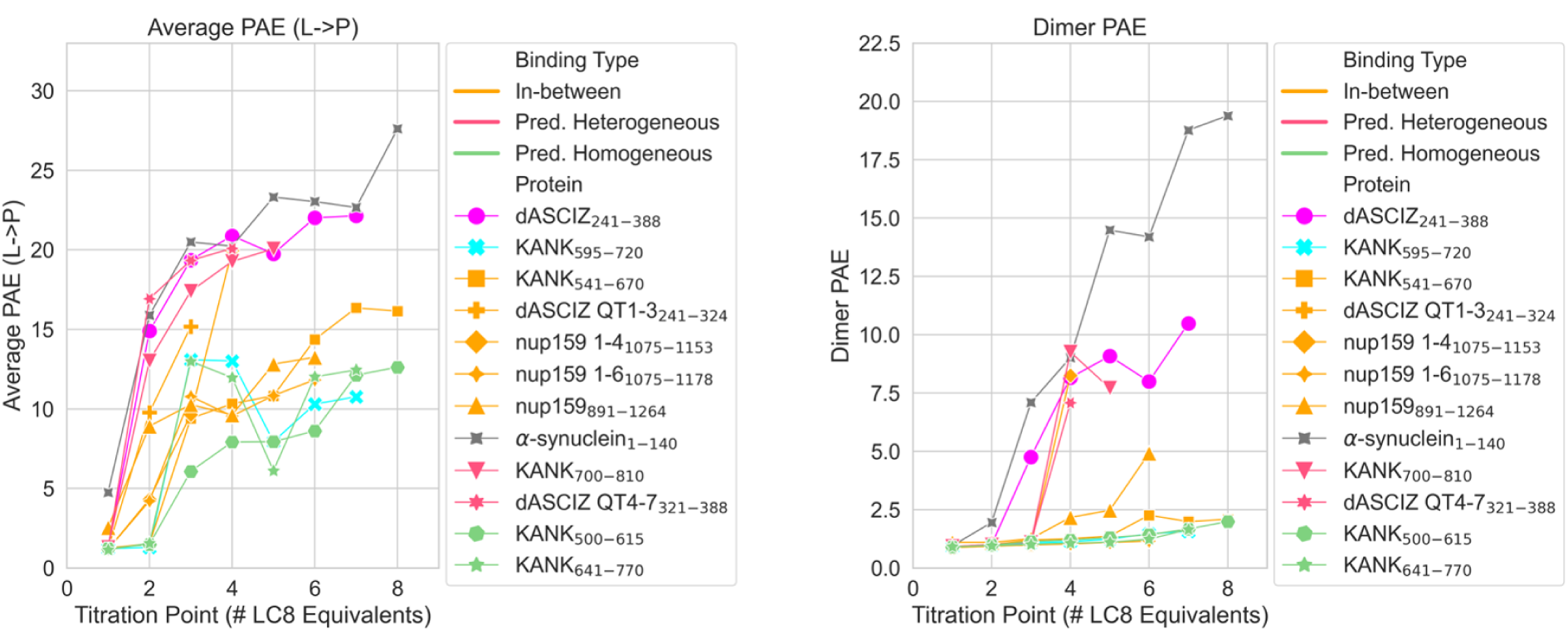
Established confidence trends are retained in a larger selection of LC8 binders with less extensive characterization in the literature. Plots of (left) the average PAE values of the motifs when structures are aligned to the pertinent LC8 and (right) the average PAE values across the LC8 dimer interface across titrations of homogeneous binders (cyan), heterogeneous binders (magenta), non-binders (grey), proteins which bind with behavior on the spectrum between homogeneous and heterogeneous (orange), proteins predicted to bind heterogeneously (warm pink), and proteins predicted to bind homogeneously (pistachio green).

Considering additional constructs of KANK1^51^, in regions known to bind cooperatively with the thoroughly characterized KANK1_595-720_, specifically KANK1_500-615_ and KANK1_641-770_, shows results that are consistent with homogeneous binders. Conversely, KANK1_700-810_ (which weakly binds LC8) and the region of dASCIZ^49^ containing the fourth through seventh binding sites (dASCIZ_321-448_) produce titrations consistent with heterogeneous binders. Finally, constructs of the LC8 binding domain of nup159^58,59^, along with KANK1_541-670_ (which contains the hinge region of the KANK1 rod), and dASCIZ_241-324_ (holding LC8 sites QT1, QT2, and QT3) all exhibit behavior between the extremes previously established. These results are in line with the available, albeit limited, characterization of each^49,51,58^. Supplemental Figures 11-19 show the LC8 occupancy plots across titrations for each of these additional partners, illustrating their consistency with the trends shown in Figure 7.

### Predicting behavior and stoichiometry of evolutionarily related partners

Lastly, proteins which are evolutionarily related can be reasonably expected to serve similar purposes and therefore assemble similarly. Therefore, we can investigate the assembly behavior of Drosophila KANK and Human ASCIZ as predicted by AlphaFold titrations with an expectation to see homogeneous and heterogeneous assemblies, respectively. The results of these titrations are shown in Figure 8.

**Figure 8.**
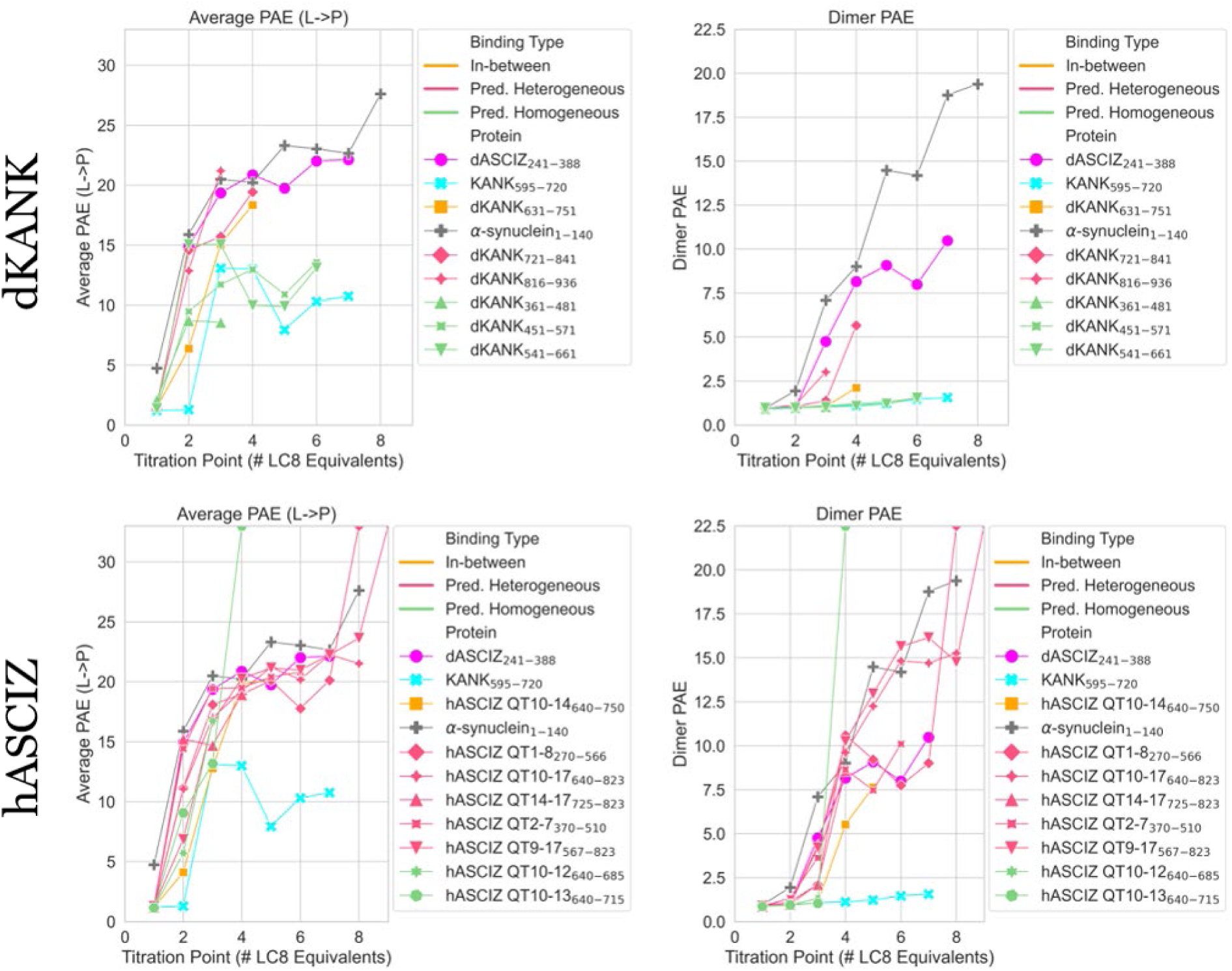
Established confidence trends suggest complex ensemble behavior of uncharacterized LC8 partners consistent with hypotheses based on evolutionary relationships. (Top) Drosophila KANK-L2 and (bottom) human ASCIZ LBD were parsed into subsequences and predicted with AlphaFold for analysis. Plots of (left) the average PAE values of the motifs when structures are aligned to the pertinent LC8 and (right) the average PAE values across the LC8 dimer interface across titrations of homogeneous binders (cyan), heterogeneous binders (magenta), non-binders (grey), proteins which bind with assembly behavior between homogeneous and heterogeneous (orange), proteins which are here predicted to bind heterogeneously (warm pink), and proteins which are here predicted to bind homogeneously (pistachio green).

In line with expectations, dKANK is generally predicted to form homogeneous ensembles with LC8, at least for the region from residues 420-660 (see Supplemental Figures 20-25 for plots of LC8 occupancy proportions of each tested construct). Beyond this region of the protein, LC8 may bind heterogeneously or at positions few and far between. Notably, this method enables prediction of the number of LC8 binding sites in each construct of the protein, with dKANK_361-481_ only showing confident predictions up to the third titration point.

The results of the hASCIZ analysis are interesting because while they suggest that binding is generally heterogeneous, as expected, there are regions of the protein which may bind LC8 to form homogeneous ensembles, specifically QT10-12 and QT10-13 titrations are indicative of homogeneous ensembles, while QT10-14 portrays behavior somewhere between homogeneous and heterogeneous assembly. Additionally, the AlphaFold titrations provide another check on other motif prediction methods. Together, LC8Pred^60^ and AlphaFold-Pred^31^ (our AlphaFold-based motif predictor), predict 17 LC8 binding sites in hASCIZ, located between residues 270 and 823. However, these AlphaFold titrations suggest that two of those predicted sites do not bind, specifically site 1 (as numbered) predicted by both alternative methods, anchored at residue 284 (TDKQTLTT) and site 11, unconfidently predicted by LC8Pred anchored at residue 659 (SELSTMTT). This can be seen in Figure 8 in which each titration involving a construct containing either of these predicted sites, rapidly increases in uncertainty at the final titration point. Supplemental Figures 26-33 contain plots of the LC8 occupancy proportion throughout the titrations for each of these constructs and show no occupancy for predicted sites 1 and 11. Supplemental Figure 34 shows the positions of the LC8Pred and the AlphaFold-Pred predicted LC8 binding sites on hASCIZ.

## DISCUSSION

In this work, we demonstrate that AlphaFold predictions encode physically meaningful information about ensemble behavior in multivalent protein–protein interactions. By performing systematic AlphaFold titrations of LC8 with binding partners of known interaction modes, we show that confidence measures—particularly predicted aligned errors (PAEs)—scale in distinct, reproducible ways that reflect whether a system forms homogeneous assemblies, heterogeneous ensembles, or lacks stable binding altogether. These results extend the utility of AlphaFold beyond static structure prediction and establish a framework for interpreting confidence landscapes as proxies for conformational and interaction heterogeneity.

### AlphaFold understands heterogeneity, but lacks a method for uniquely reporting it

The uncertainties in a prediction involving twelve proteins and 1140 amino acids (Figure 4b) are much larger than those seen in a prediction involving four proteins and 428 amino acids (Figure 4a). This is partially due to the size of the prediction, with approximately three times the atoms being predicted in the former, but it is also partially due to an increase in the degrees of freedom available to each of those atoms. In the larger prediction, AlphaFold must not only answer what can bind where, but also which of these LC8s are better in one position than another. While we, the users, understand that the identity of each individual LC8 is redundant and does not matter, AlphaFold does not know as such and does not simply disentangle this redundancy from its confidence constraints. This situation indicates that a greater degree of flexibility corresponds to a decrease in confidence by AlphaFold in its predictions. But to what degree?

These observations suggest that AlphaFold’s confidence metrics reflect multiple dimensions of uncertainty, including structural heterogeneity, prediction inaccuracy, and potentially other factors, of which only the aggregate magnitude is reported to the user (Figure 9). Upon considering this, several previously puzzling observations in the field become easier to interpret. Numerous studies have shown that regions with low pLDDT scores may correspond either to inaccurate predictions or to intrinsically disordered regions^33–35^. Importantly, when these disordered regions fold upon binding, their pLDDT scores increase in confidence. Thus, regions with high conformational complexity exhibit high uncertainty until their conformational space is restricted, at which point confidence increases. This behavior is consistent with a model in which AlphaFold confidence metrics encode information about structural heterogeneity in addition to prediction inaccuracy. A similar interpretation may explain AlphaFold’s well-documented difficulty in predicting fold-switching proteins^43,44^. Comparisons among single-fold proteins, fold-switching proteins, and intrinsically disordered proteins reveal a striking trend: average prediction confidence decreases as the number of accessible conformational states increases^43^. This inverse relationship between confidence and conformational diversity further supports the idea that AlphaFold retains information about the heterogeneity of the underlying protein structural ensembles. Because AlphaFold is designed to output the single most probable structure, its confidence metrics may provide the primary avenue for communicating information about conformational heterogeneity. Rather than reflecting prediction accuracy alone, these metrics may therefore encode latent information about the complexity and diversity of the underlying structural ensemble.

**Figure 9.**
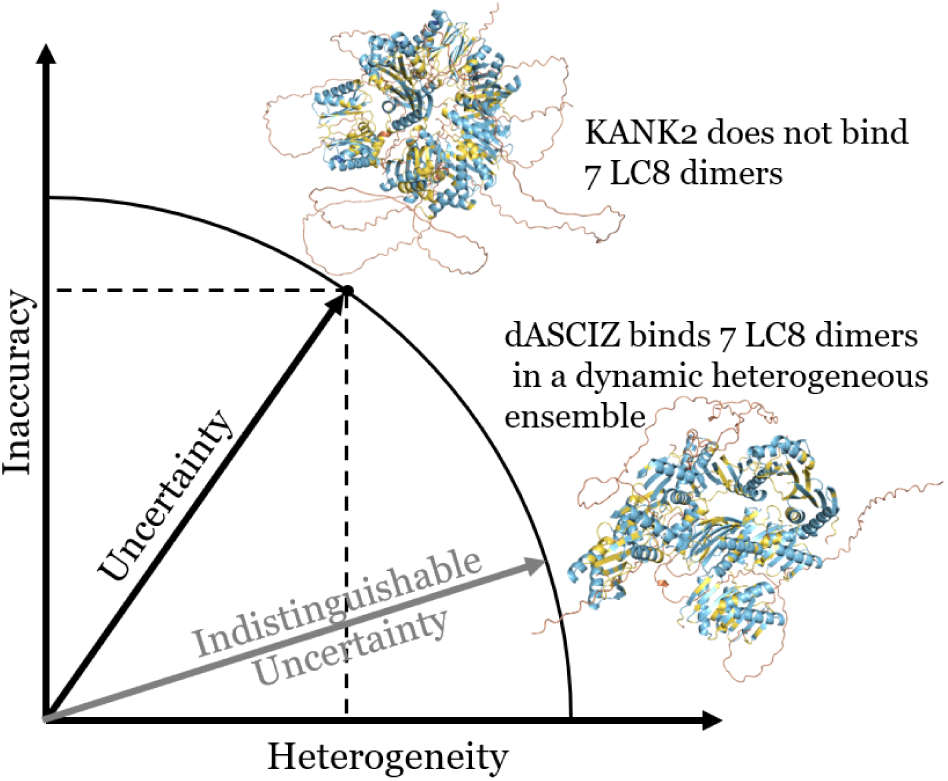
Schematic illustration of our proposed framework of AlphaFold’s confidence metrics as multidimensional. Within this framework, the estimation of how likely a prediction is to be wrong, or inaccurate, is convoluted with a description of how inherently heterogeneous a given complex is predicted to be resulting in an aggregated “uncertainty” value. Because of this, two complexes of differing validity can be assigned identical descriptions of uncertainty.

### A single molecule perspective: deviations from global trends reveal biophysical characteristics

Our AlphaFold titration framework provides an almost “single-molecule” view of multivalent assemblies, enabling interrogation of the behavior of specific stoichiometric states in isolation rather than averaged across the entire ensemble. From this perspective, at least two deviations from the global titration trends warrant discussion because they reflect underlying biophysical mechanisms.

For many of the homogeneous binders, the titration traces exhibit distinct inflection points where reported uncertainty in predictions decrease. In the case of KANK_595-720_, we hypothesize that the increased confidence in the prediction at the fifth through the seventh titration points reflect the strong positive cooperativity reported experimentally for this interaction^51^. In this model, complexes with fewer bound LC8 dimers are less stable than assemblies with higher LC8 occupancy. Progressive LC8 binding effectively “zippers” the two KANK chains together driving the protein complex toward the fully occupied stoichiometry in which seven LC8 dimers bridge two KANK molecules. The increase in AlphaFold confidence at these higher occupancies is therefore consistent with the emergence of a more constrained and thermodynamically favored assembly.

On the other hand, some of the heterogeneous partners exhibit early titration points which more closely resemble the behavior of the homogeneous systems than the overall heterogeneous trend. This observation is likewise consistent with experimental measurements. For example, the second titration point of the dASCIZ QT2-4 region is predicted with high confidence which is reflective of experimental data that binding sites 2 and 3 interact cooperatively due to the short linker separating them^49,55,56^. This result suggests that local cooperative interactions can transiently stabilize specific sub-stoichiometric states, even within systems that ultimately display substantial stoichiometric heterogeneity. More broadly, it highlights how AlphaFold metrics can reflect when cooperativity operating at individual binding-site pairs coexists with, and may potentially drive, heterogeneity at the level of the complete assembly.

### Facilitating the characterization of experimentally challenging assemblies

Elucidating the ensemble behavior of multivalent protein complexes typically requires extensive biophysical characterization, and in many cases, the integration of results from multiple complementary studies^49,51,55,56,58,59^. Nevertheless, such information is vital for understanding the functional consequences of multivalent interactions and predicting how they influence the extended physiological context. The approach presented here provides a computational framework for probing ensemble behavior of these systems prior to detailed experimental investigation. By offering researchers an initial view of ensemble behavior and stoichiometric complexity, it can guide formulation of hypotheses and experimental design, accelerating characterization of multivalent assemblies and heterogeneous protein complexes.

The principles identified in this study should be generally applicable to a broad range of protein systems, but may be particularly valuable to research involving intrinsically disordered proteins, multivalent assemblies, hub proteins, and regulatory interaction pathways. For new applications, we recommend first running predictions and titrations of a set of generally well-known, analogous complexes. Such calibration can help establish the expected range of confidence-metric responses and identify structural domains amenable for analysis. In particular, useful targets should exhibit robust confidence metric signals, distinguishable ensemble behavior, and a systematic response to increasing conformational and compositional complexity. Establishing such benchmarks will enable confidence metrics to be interpreted in a biophysical context, transforming them from measures of prediction quality into probes of ensemble behavior. In this way, AlphaFold titrations may provide a practical route toward characterizing the otherwise difficult-to-access heterogeneity that underlies many multivalent and intrinsically disordered protein assemblies.

## CONCLUSIONS

While AlphaFold, and other structure prediction algorithms like it, seem incapable of reliably producing ensembles of structures for proteins and protein complexes which do not adopt a single stable conformation, we show that information regarding the propensity of the underlying complex to exist in multiple distinct conformations may actually be present in these structure predictions. Close examination of AlphaFold’s PAE scores successfully distinguishes the three classes of homogeneous binders, heterogeneous binders, and non-binders for complexes formed by the hub protein LC8 and its binding partners. Inclusion of this information in the toolbox of biophysical researchers will streamline experimental design and investigation strategies for the classically time- and resource-intensive process of identifying and characterizing dynamic ensembles, including intrinsically disordered proteins. Our proposition of the multidimensional aspect of the uncertainty metrics of structure prediction algorithms could inform better design in future iterations of these algorithms.

## SUPPORTING INFORMATION DESCRIPTION

The supporting information consists of 34 Supporting Figures. Figures S1-33 contain the occupancy plots for each LC8 titration included in the paper, excluding the ones presented in Figure 6. Figure S34 contains the sequence of human ASCIZ and highlighted regions corresponding to reported and predicted sites of LC8 binding.

## ACKNOWLEDGEMENTS

Thank you to members of the Barbar Lab for helpful discussion and feedback. The authors are grateful for support from the National Institutes of Health under grant GM141733 to EJB. DRW and JMV were supported in part by the Oregon State University, Division of Research and Innovation, 2026 Research Advancement Academy Seed Funds.

## Notes

### Competing Interest Statement

The authors have declared no competing interest.

