## Supplemental Figures 1-34 for "AlphaFold Confidence Metrics Differentiate Homogeneous and Heterogeneous Dynamic and Multivalent Protein Complexes"

Supplemental Information for: Homogeneous or Heterogeneous Dynamic IDP Complexes: An AlphaFold-Based Differentiator

*Corresponding author: DRW – [walkedou@oregonstate.edu](mailto:walkedou@oregonstate.edu)

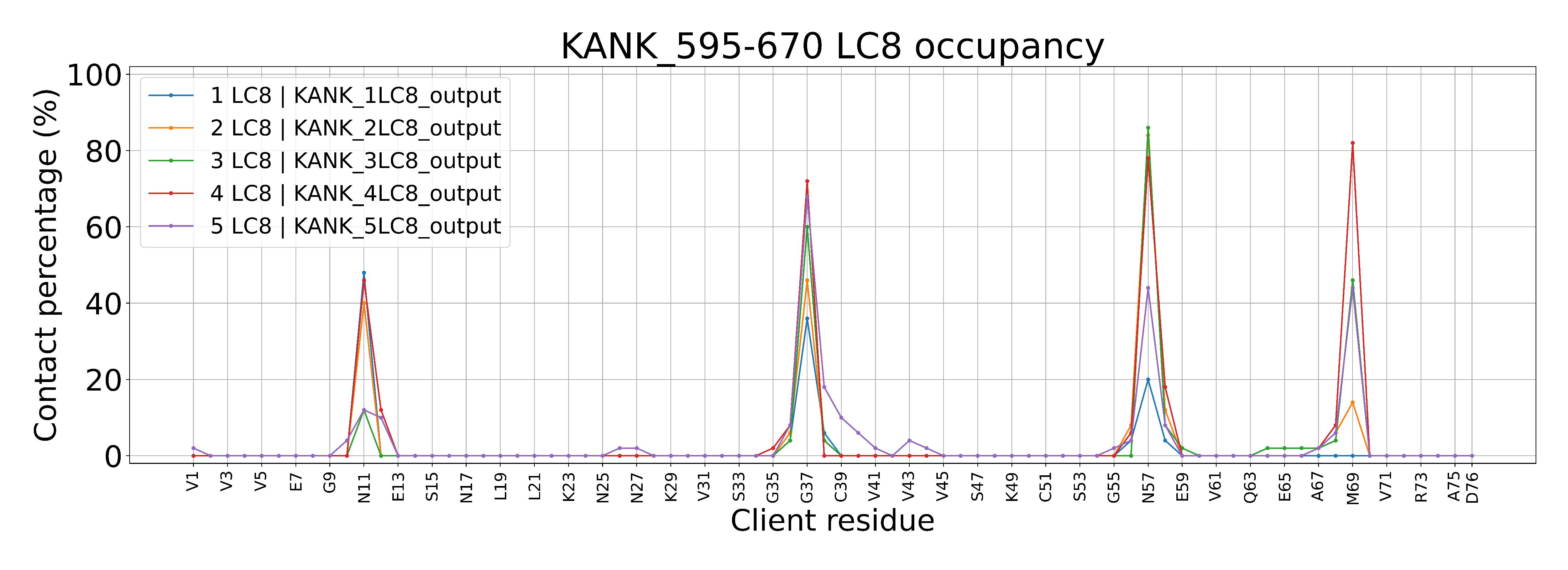
**SUPPLEMENTAL FIGURES**

**Supplemental Figure 1.** LC8 occupancy across the AlphaFold titration of KANK residues 595–670. The plot shows the percentage of predicted structures at each titration point in which each KANK residue is within 5 Å of G63 of any LC8. LC8 is repeatedly placed at several specific positions along the KANK sequence as the number of LC8 dimers increases. This region is part of the KANK1 LC8-binding domain used in the manuscript as an example of homogeneous binding behavior.

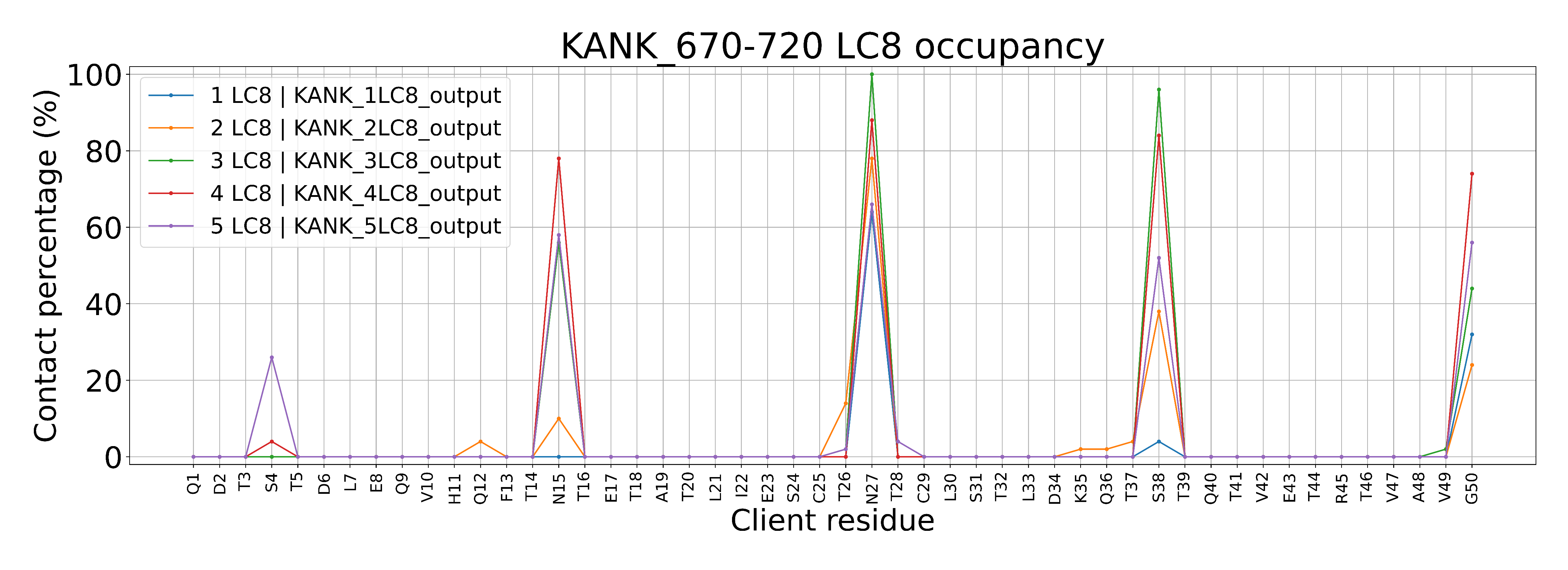
**Supplemental Figure 2.** LC8 occupancy across the AlphaFold titration of KANK residues 670–720. The plot shows the percentage of predicted structures at each titration point in which each KANK residue is within 5 Å of G63 of any LC8. Several positions show strong and repeated LC8 occupancy across different titration points. This region is part of the KANK1 LC8-binding domain used in the manuscript as an example of homogeneous binding behavior.

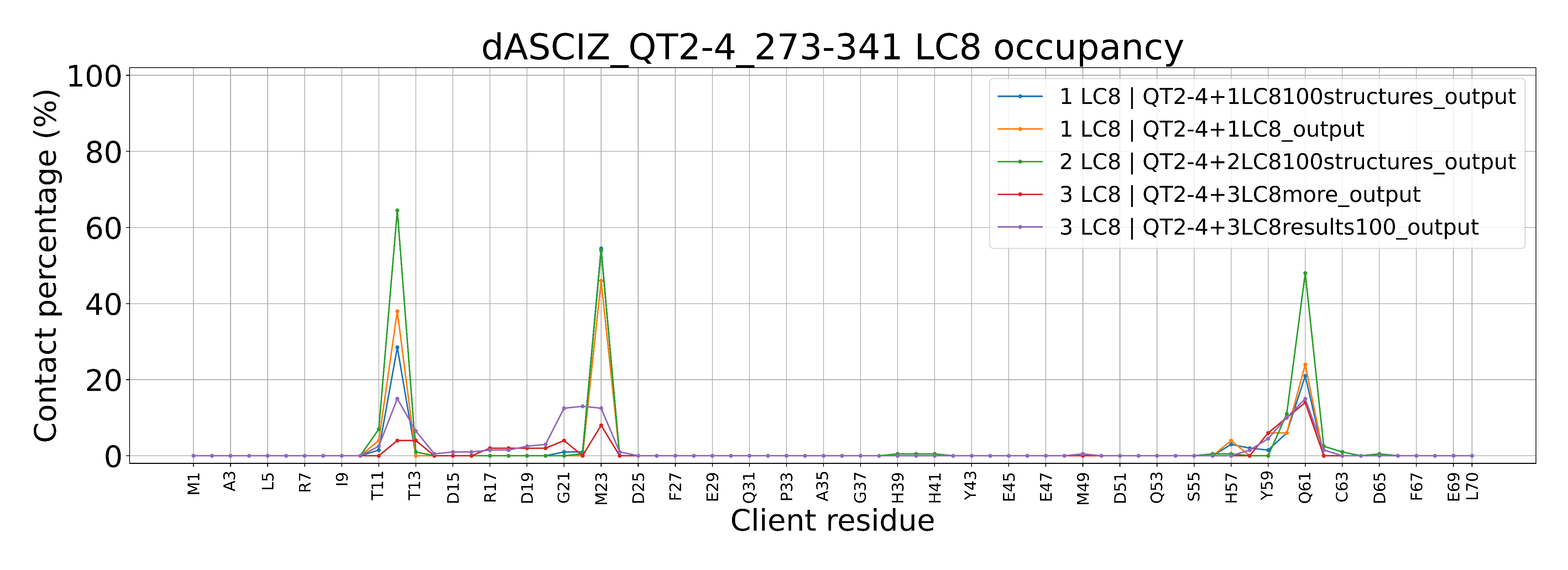
**Supplemental Figure 3.** LC8 occupancy across the AlphaFold titration of the dASCIZ QT2–4 region, residues 273–341. The plot shows the percentage of predicted structures at each titration point in which each dASCIZ residue is within 5 Å of G63 of any LC8. LC8 is repeatedly placed at several positions, but the amount of occupancy changes between titration points. This region is part of the dASCIZ LC8-binding domain used in the manuscript as an example of heterogeneous binding behavior.

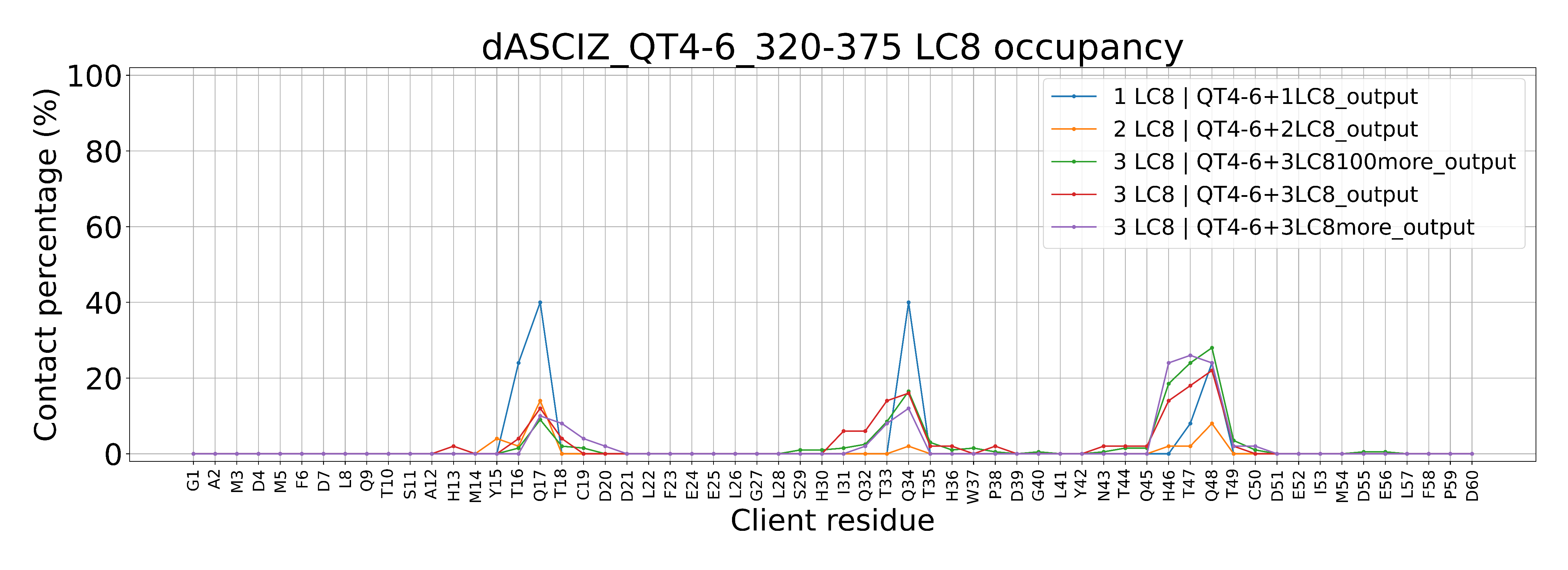
**Supplemental Figure 4.** LC8 occupancy across the AlphaFold titration of the dASCIZ QT4–6 region, residues 320–375. The plot shows the percentage of predicted structures at each titration point in which each dASCIZ residue is within 5 Å of G63 of any LC8. Several positions show LC8 occupancy, but the contact percentages vary across the titration. This region is part of the dASCIZ LC8-binding domain used in the manuscript as an example of heterogeneous binding behavior.

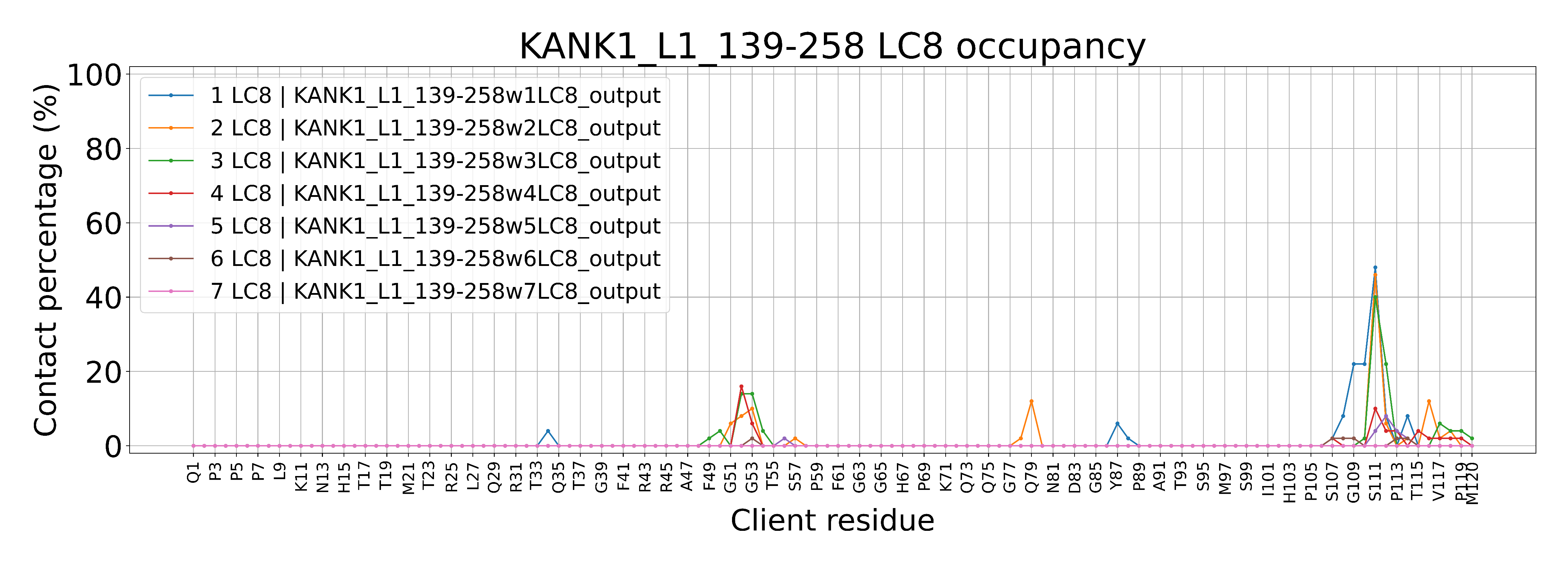
**Supplemental Figure 5.** LC8 occupancy across the AlphaFold titration of KANK1 residues 139–258. The plot shows the percentage of predicted structures at each titration point in which each KANK1 residue is within 5 Å of G63 of any LC8. Most residues show little LC8 occupancy, while a few positions show repeated contacts. These peaks show where AlphaFold most often places LC8 along this KANK1 region. This region is part of a non-LC8-binding region of KANK1 used in the manuscript as an example of non-binding behavior.

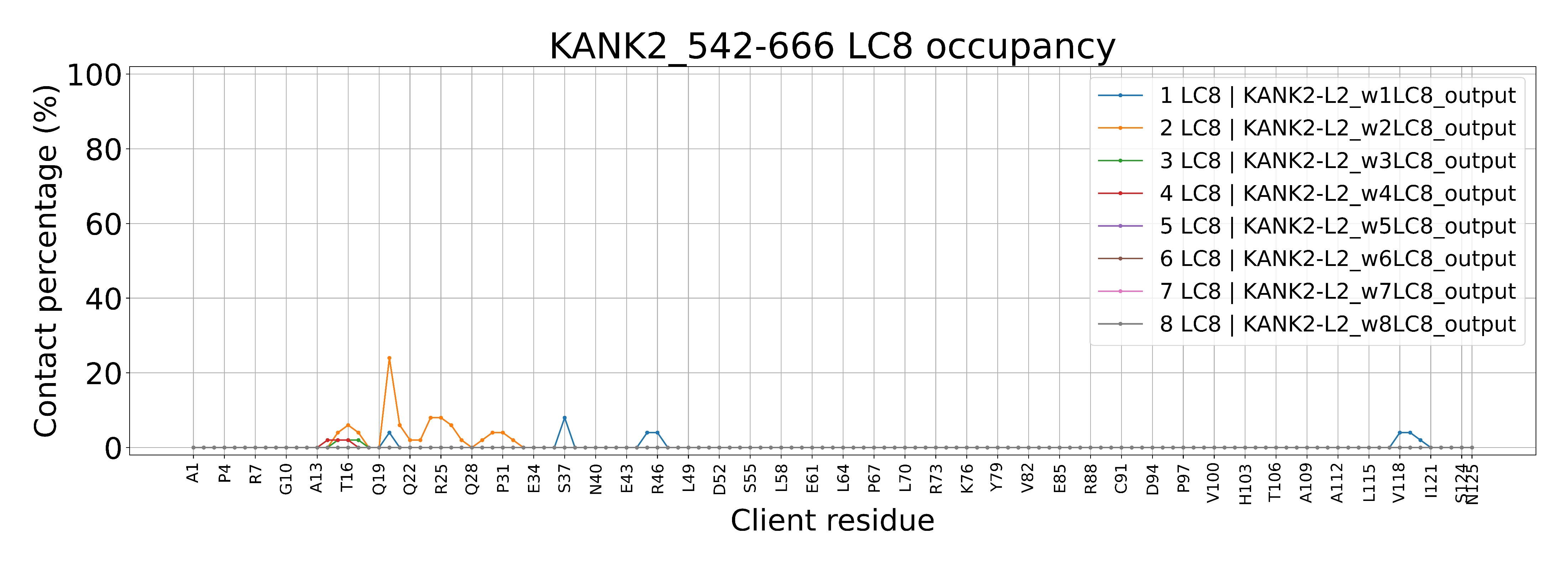
**Supplemental Figure 6.** LC8 occupancy across the AlphaFold titration of KANK2 residues 542–666. The plot shows the percentage of predicted structures at each titration point in which each KANK2 residue is within 5 Å of G63 of any LC8. LC8 occupancy is low across most of the sequence, with a small number of localized peaks. These peaks show the positions where LC8 is most often placed in the predicted structures. This region is part of a non-LC8-binding region of KANK2 used in the manuscript as an example of non-binding behavior.

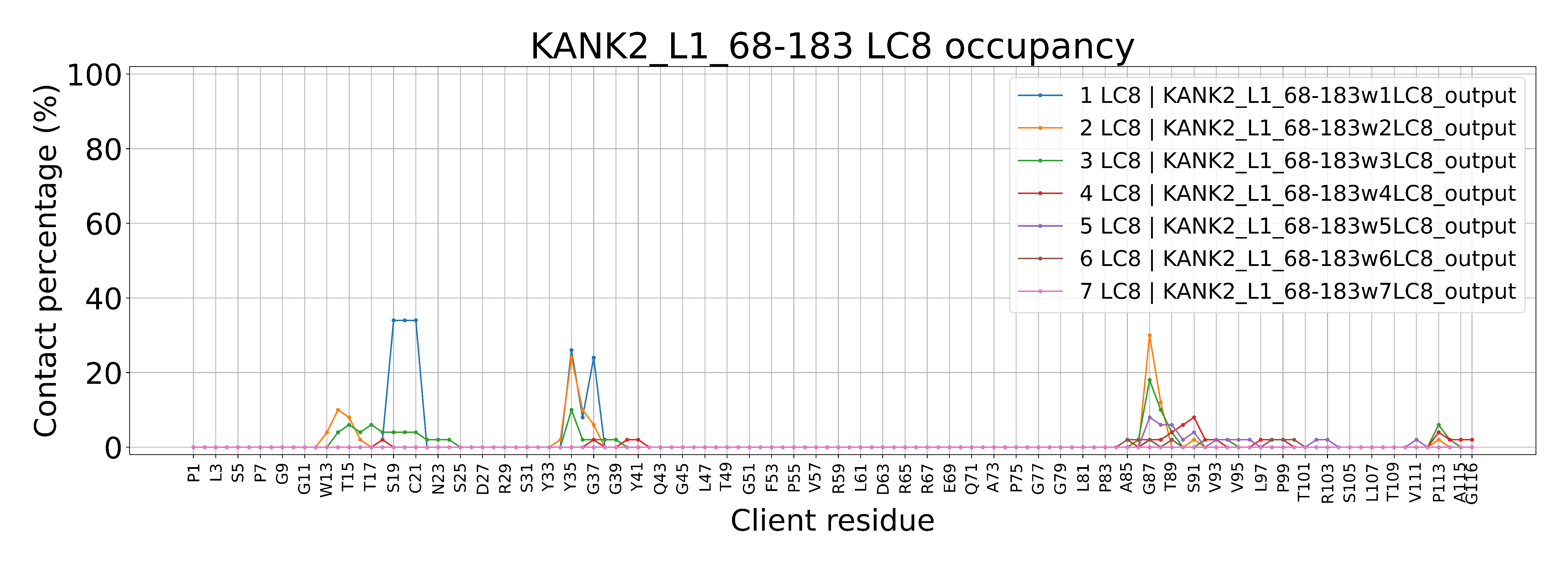
**Supplemental Figure 7.** LC8 occupancy across the AlphaFold titration of KANK2 residues 68–183. The plot shows the percentage of predicted structures at each titration point in which each KANK2 residue is within 5 Å of G63 of any LC8. Several regions show repeated LC8 contacts, while most of the sequence has low occupancy. The pattern shows that AlphaFold places LC8 more often at some positions than at others. This region is part of a non-LC8-binding region of KANK2 used in the manuscript as an example of non-binding behavior.

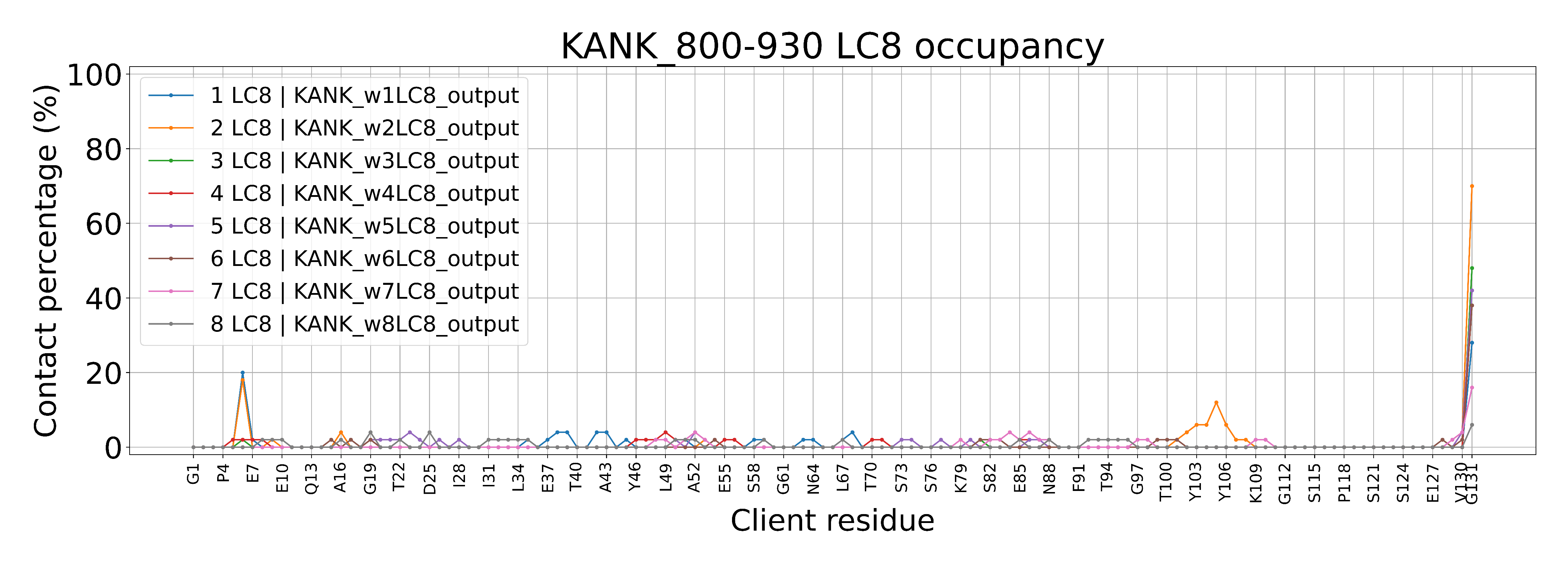
**Supplemental Figure 8.** LC8 occupancy across the AlphaFold titration of KANK residues 800–930. The plot shows the percentage of predicted structures at each titration point in which each KANK residue is within 5 Å of G63 of any LC8. Most positions show low LC8 occupancy, with a few stronger contacts at specific residues. This indicates that LC8 placement is limited to a small number of positions within this region. This region is part of a non-LC8-binding region of KANK1 used in the manuscript as an example of non-binding behavior.

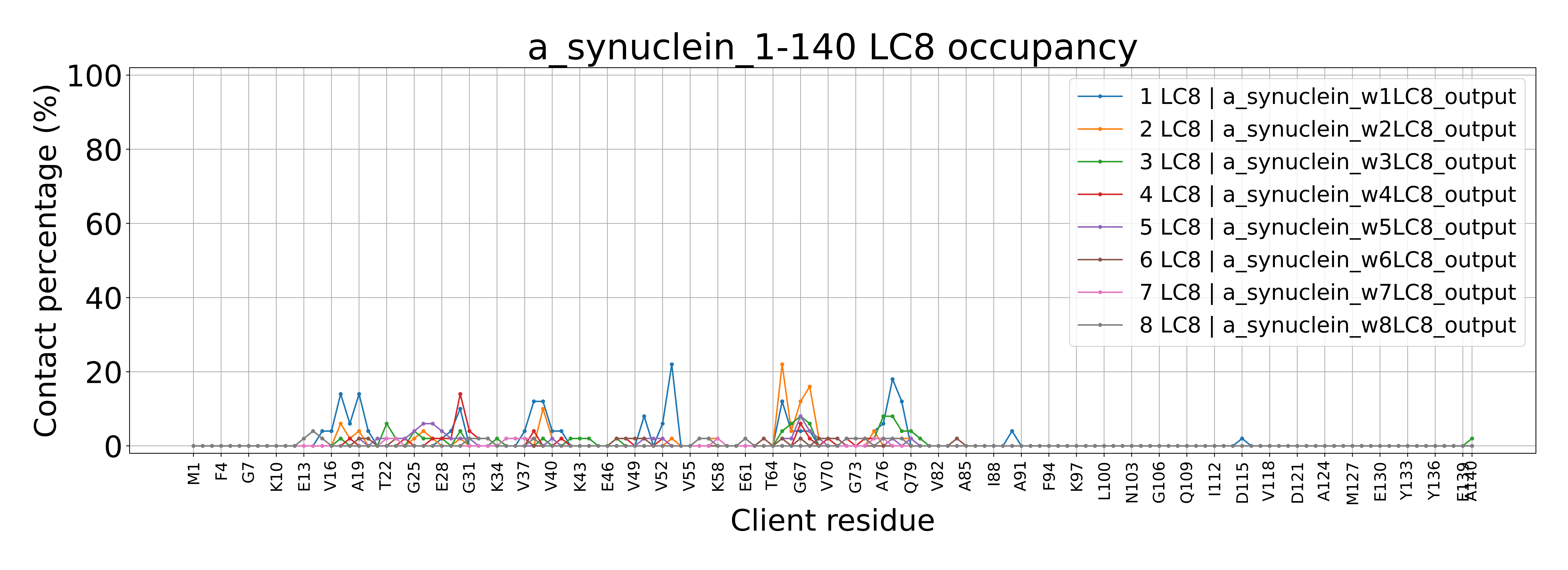
**Supplemental Figure 9.** LC8 occupancy across the AlphaFold titration of α-synuclein residues 1-140. The plot shows the percentage of predicted structures at each titration point in which each α-synuclein residue is within 5 Å of G63 of any LC8. Most residues show little or no LC8 occupancy. These peaks show where AlphaFold most often places LC8 in this region. This protein is a non-LC8-binding protein used in the manuscript as an example of non-binding behavior.

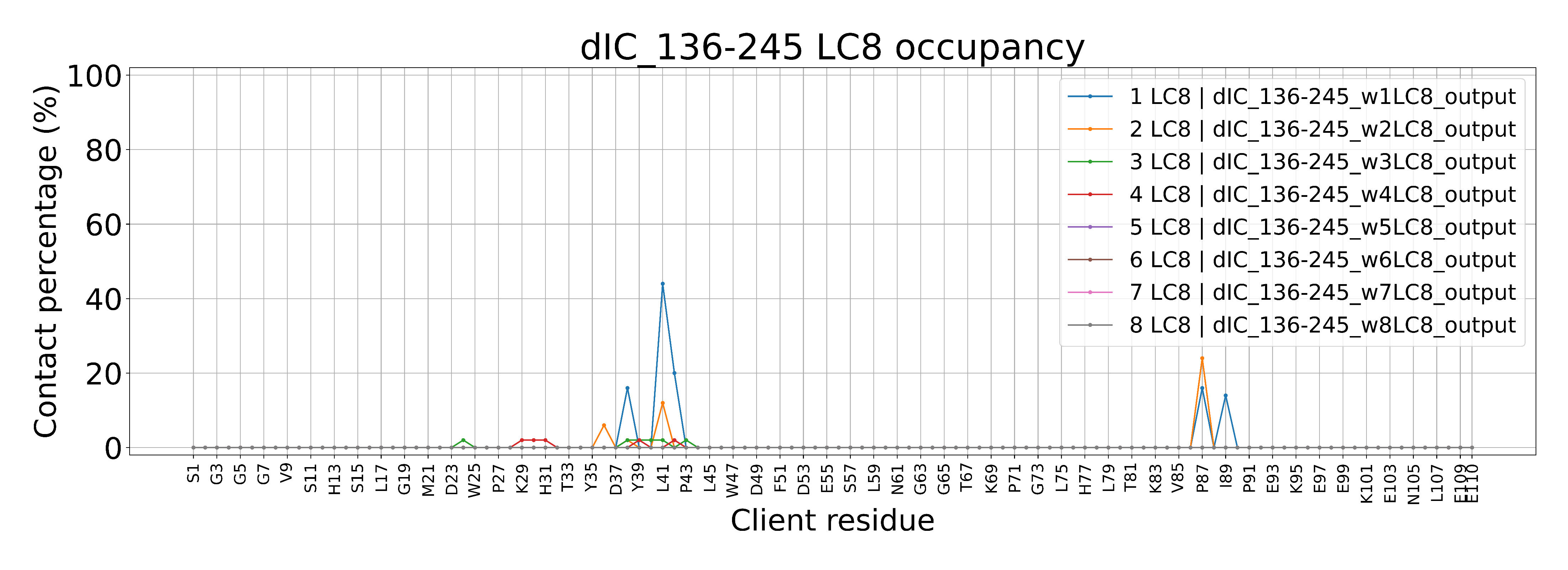
**Supplemental Figure 10.** LC8 occupancy across the AlphaFold titration of dIC residues 136–245. The plot shows the percentage of predicted structures at each titration point in which each dIC residue is within 5 Å of G63 of any LC8. Most residues show little or no LC8 occupancy, while several localized peaks are present at specific titration points. These peaks show where AlphaFold most often places LC8 in this region. This region is part of a non-LC8-binding region of dynein intermediate chain, used in the manuscript as an example of non-binding behavior.

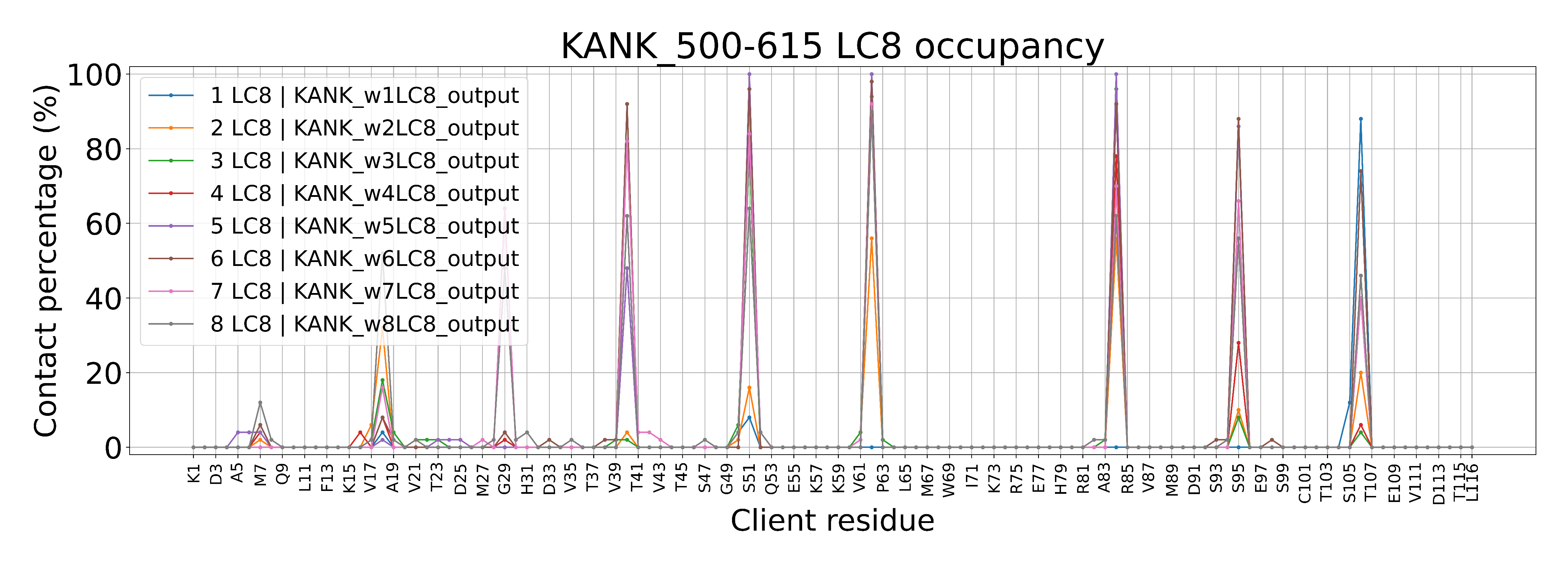
**Supplemental Figure 11.** LC8 occupancy across the AlphaFold titration of KANK residues 500–615. The plot shows the percentage of predicted structures at each titration point in which each KANK residue is within 5 Å of G63 of any LC8. Several positions show strong and repeated LC8 occupancy across the titration. This pattern is consistent with the homogeneous binding behavior described for this KANK region.

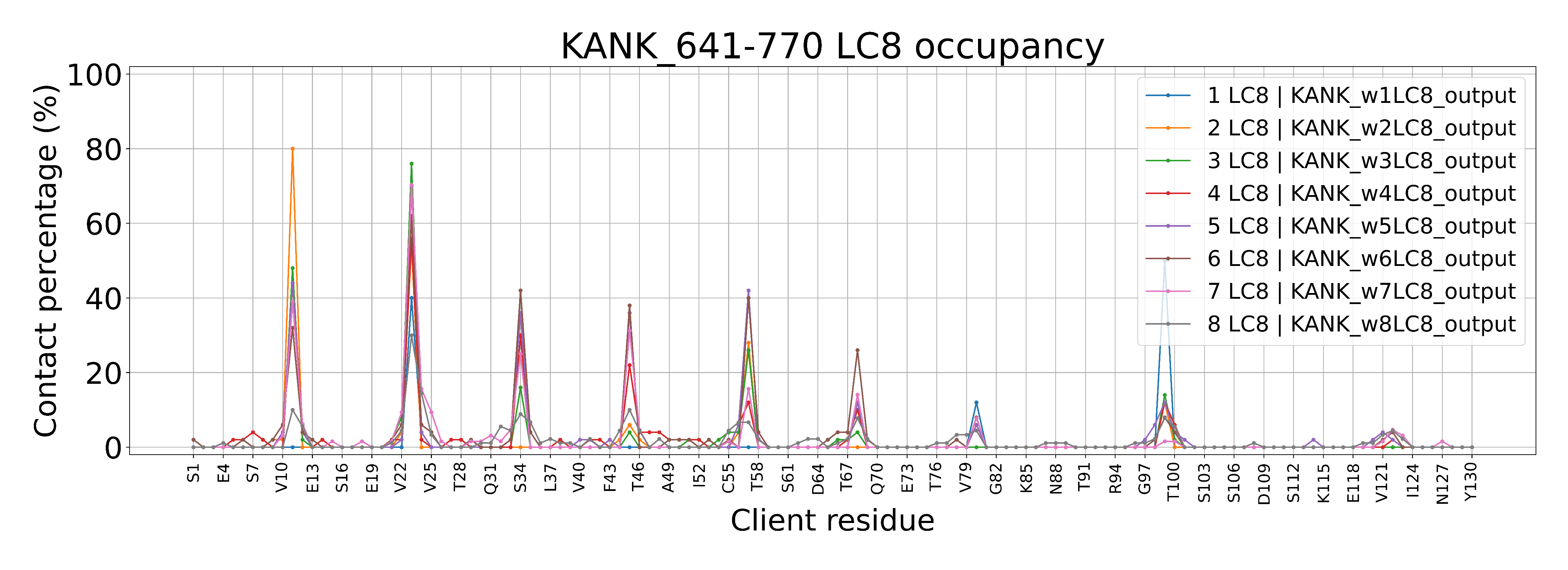
**Supplemental Figure 12.** LC8 occupancy across the AlphaFold titration of KANK residues 641–770. The plot shows the percentage of predicted structures at each titration point in which each KANK residue is within 5 Å of G63 of any LC8. Several specific positions show repeated LC8 occupancy as the number of LC8 dimers increases. This pattern is consistent with the homogeneous binding behavior described for this KANK region.

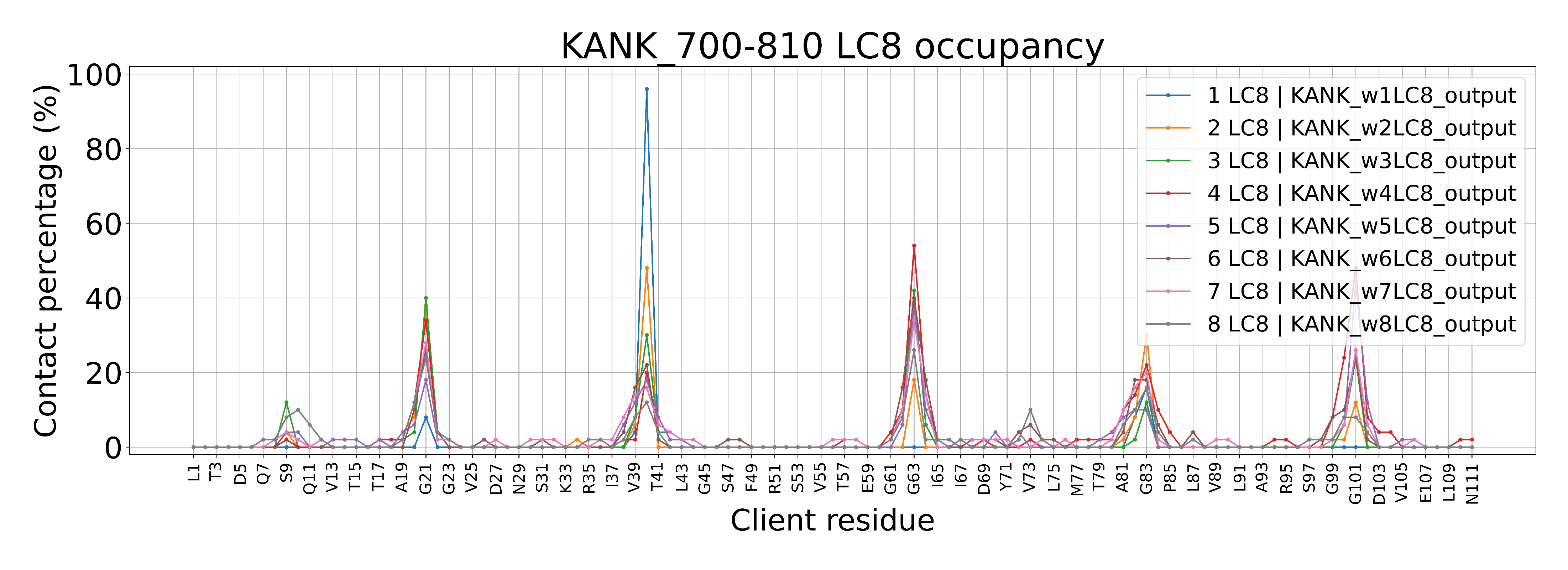
**Supplemental Figure 13.** LC8 occupancy across the AlphaFold titration of KANK residues 700–810. The plot shows the percentage of predicted structures at each titration point in which each KANK residue is within 5 Å of G63 of any LC8. LC8 is placed at several positions, but the occupancy varies substantially between titration points. This pattern is consistent with the heterogeneous behavior described for this weakly binding KANK region.

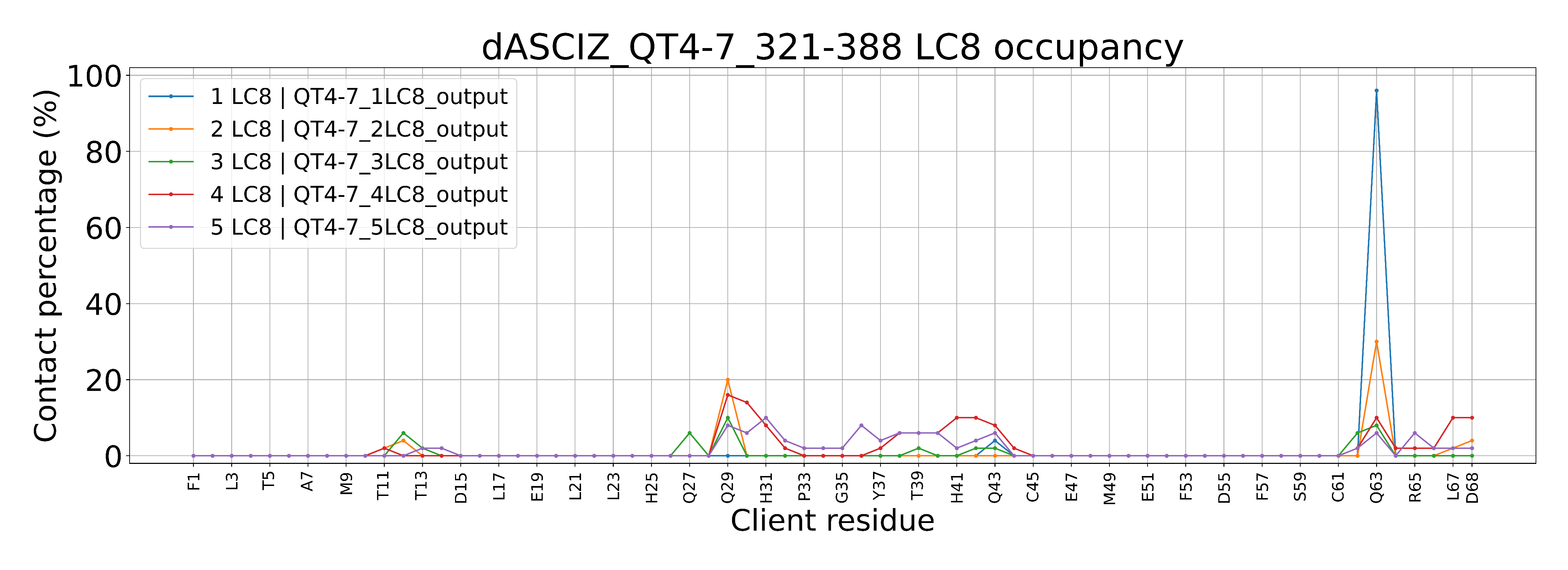
**Supplemental Figure 14.** LC8 occupancy across the AlphaFold titration of the dASCIZ QT4–7 region, residues 321–388. The plot shows the percentage of predicted structures at each titration point in which each dASCIZ residue is within 5 Å of G63 of any LC8. LC8 is placed at several positions, but the amount of occupancy changes considerably across the titration. This pattern is consistent with the heterogeneous behavior described for the dASCIZ region containing binding sites QT4–7.

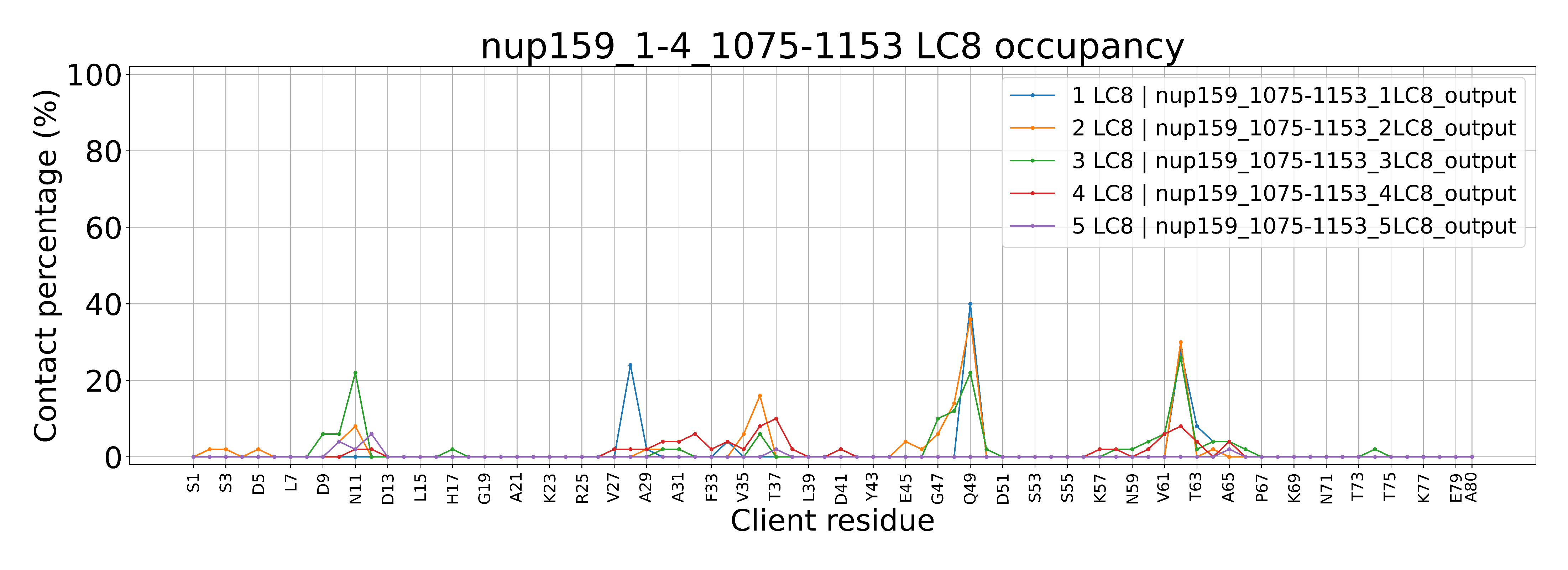
**Supplemental Figure 15.** LC8 occupancy across the AlphaFold titration of Nup159 residues 1075–1153. The plot shows the percentage of predicted structures at each titration point in which each Nup159 residue is within 5 Å of G63 of any LC8. Several positions show repeated LC8 occupancy, but the strength of the contacts varies across the titration. The manuscript describes the Nup159 constructs as showing behavior between the homogeneous and heterogeneous extremes.

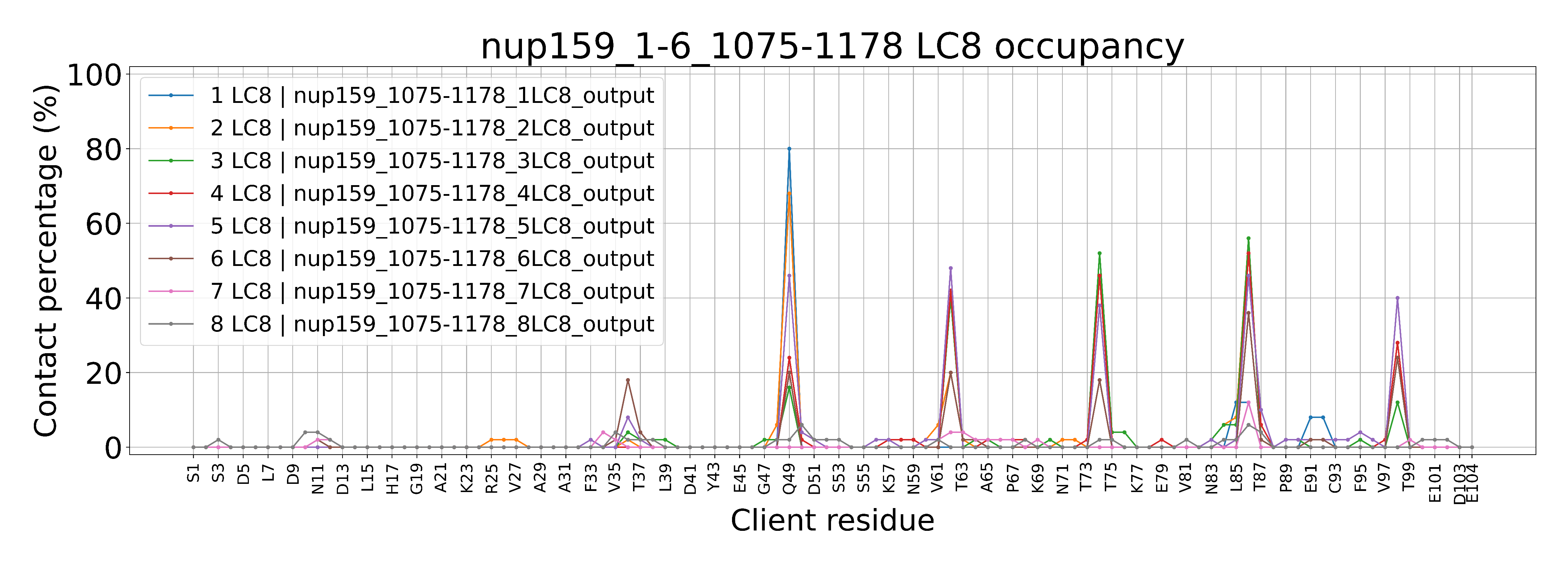
**Supplemental Figure 16.** LC8 occupancy across the AlphaFold titration of Nup159 residues 1075–1178. The plot shows the percentage of predicted structures at each titration point in which each Nup159 residue is within 5 Å of G63 of any LC8. Multiple positions show repeated LC8 occupancy across different titration points. The overall behavior is described in the manuscript as falling between homogeneous and heterogeneous binding.

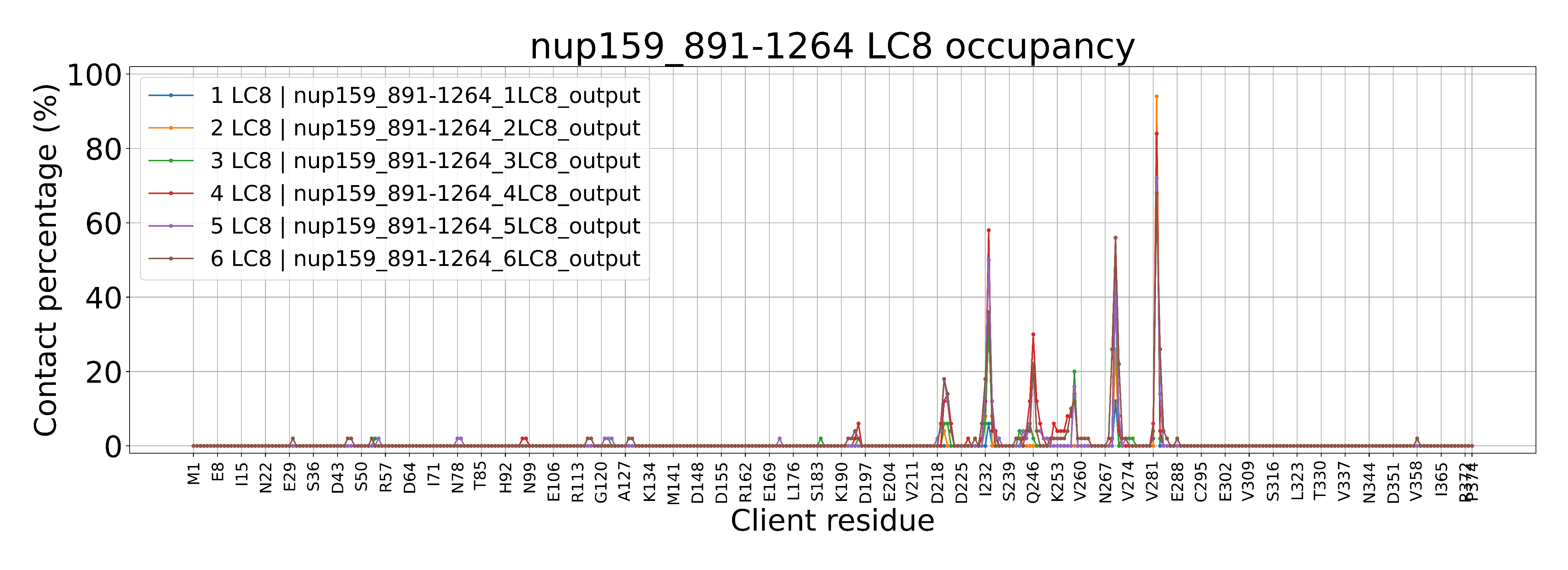
**Supplemental Figure 17.** LC8 occupancy across the AlphaFold titration of Nup159 residues 891–1264. The plot shows the percentage of predicted structures at each titration point in which each Nup159 residue is within 5 Å of G63 of any LC8. Most of the sequence has low occupancy, while several strong LC8 contacts are grouped within one part of the sequence. The Nup159 constructs are described in the manuscript as showing behavior between homogeneous and heterogeneous binding.

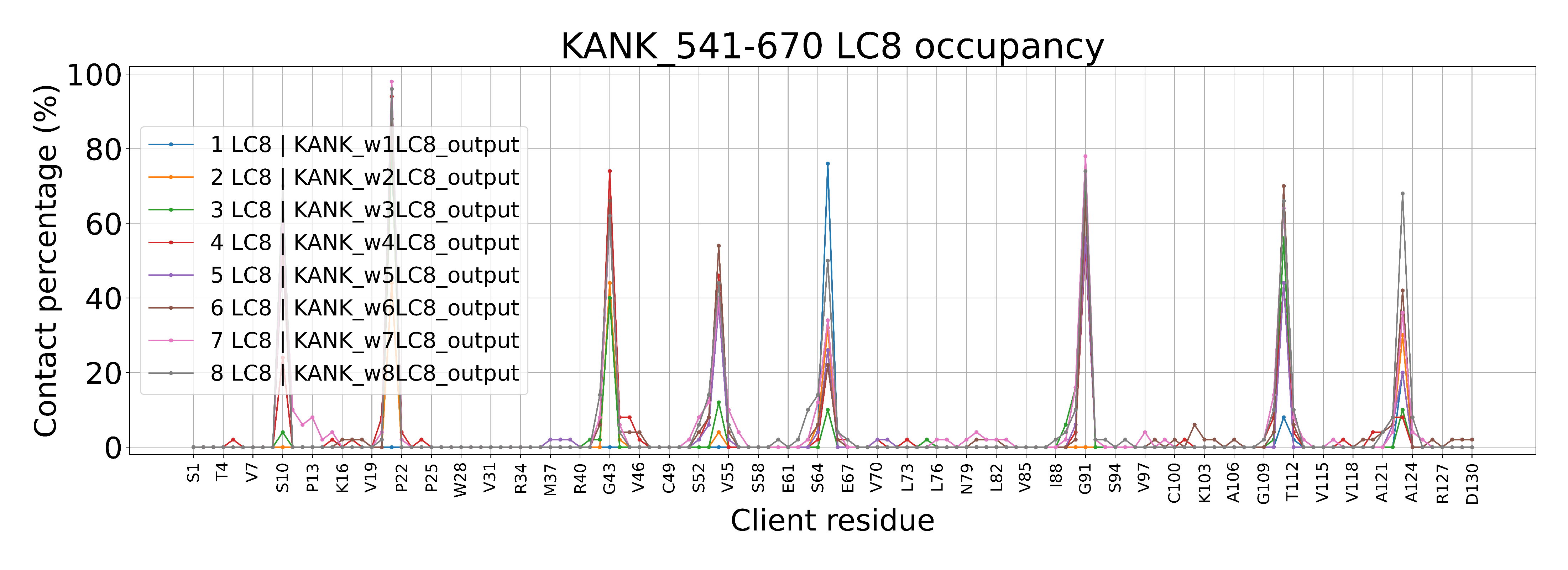
**Supplemental Figure 18.** LC8 occupancy across the AlphaFold titration of KANK residues 541–670. The plot shows the percentage of predicted structures at each titration point in which each KANK residue is within 5 Å of G63 of any LC8. Several positions show strong and repeated LC8 occupancy throughout the titration. This construct contains the hinge region of the KANK1 rod, and its overall behavior falls between the homogeneous and heterogeneous binding patterns established in this study.

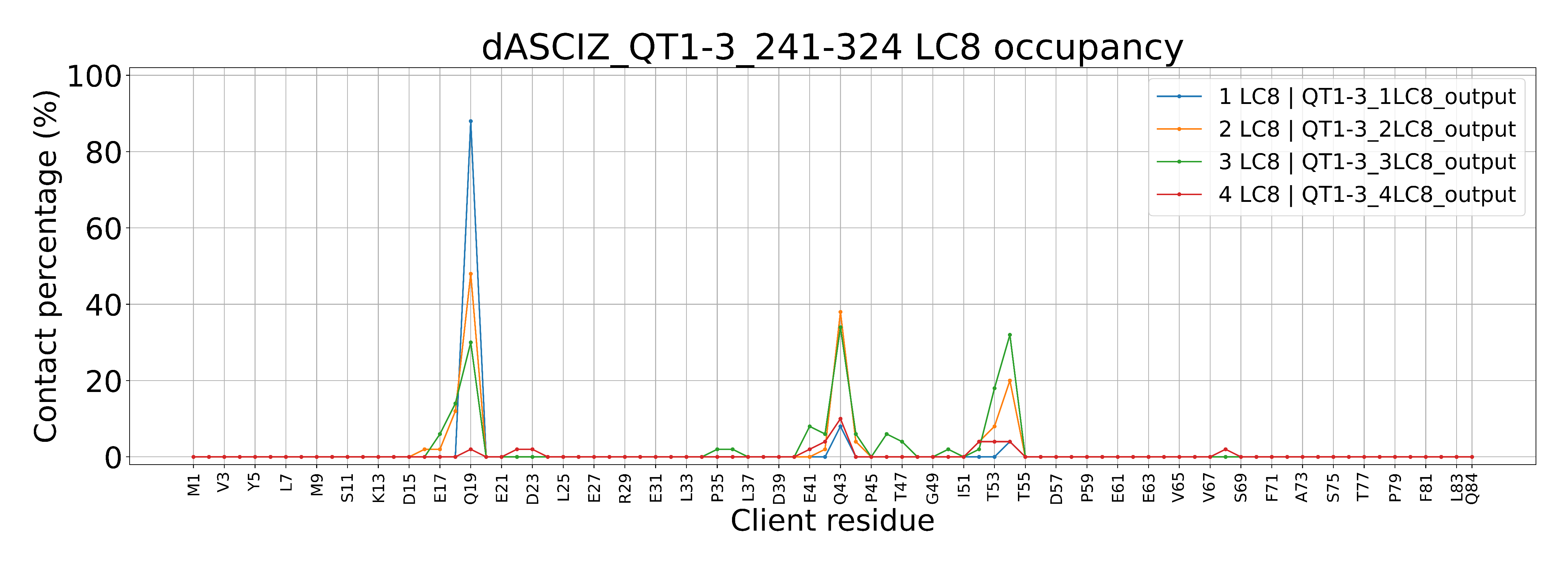
**Supplemental Figure 19.** LC8 occupancy across the AlphaFold titration of the dASCIZ QT1–3 region, residues 241–324. The plot shows the percentage of predicted structures at each titration point in which each dASCIZ residue is within 5 Å of G63 of any LC8. LC8 is repeatedly placed at several positions, although the amount of occupancy differs between titration points. The manuscript describes this QT1–3 construct as showing behavior between the homogeneous and heterogeneous extremes.

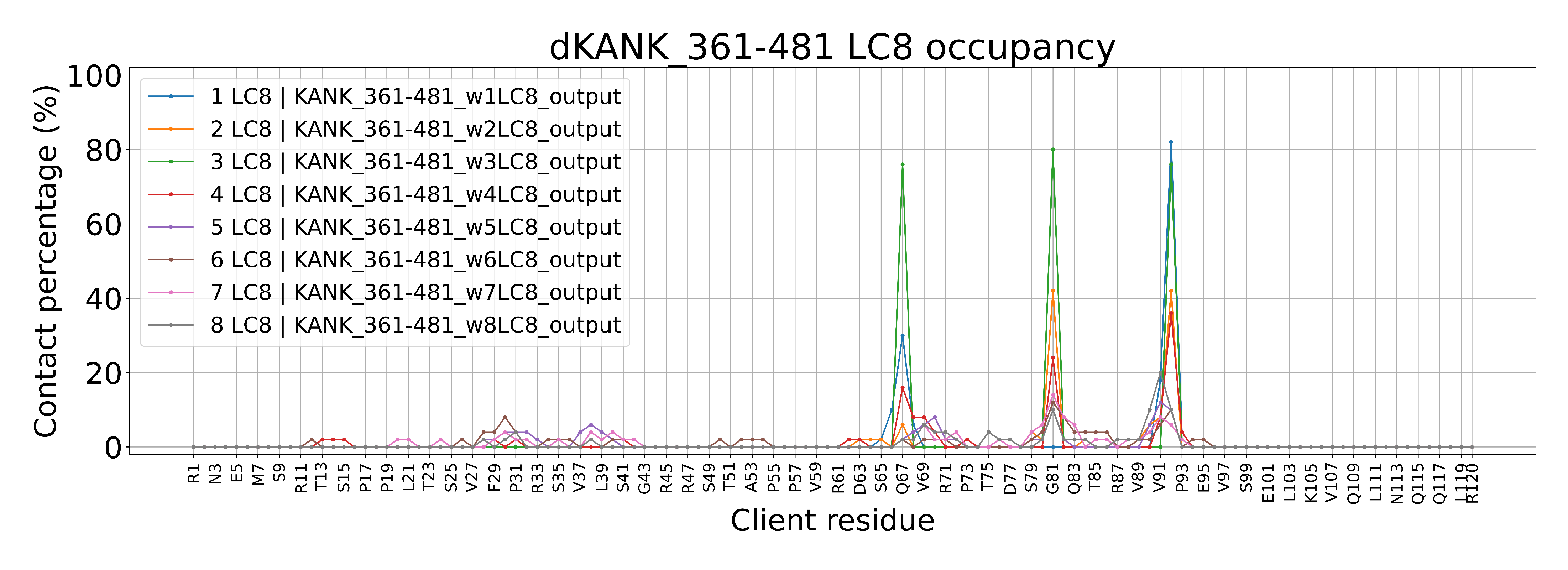
**Supplemental Figure 20.** LC8 occupancy across the AlphaFold titration of dKANK residues 361–481. The plot shows the percentage of predicted structures at each titration point in which each dKANK residue is within 5 Å of G63 of any LC8. Several positions show strong LC8 occupancy at the earlier titration points, while occupancy becomes much lower as additional LC8 dimers are added. This agrees with the manuscript observation that this construct shows confident predictions only up to approximately three LC8 dimers.

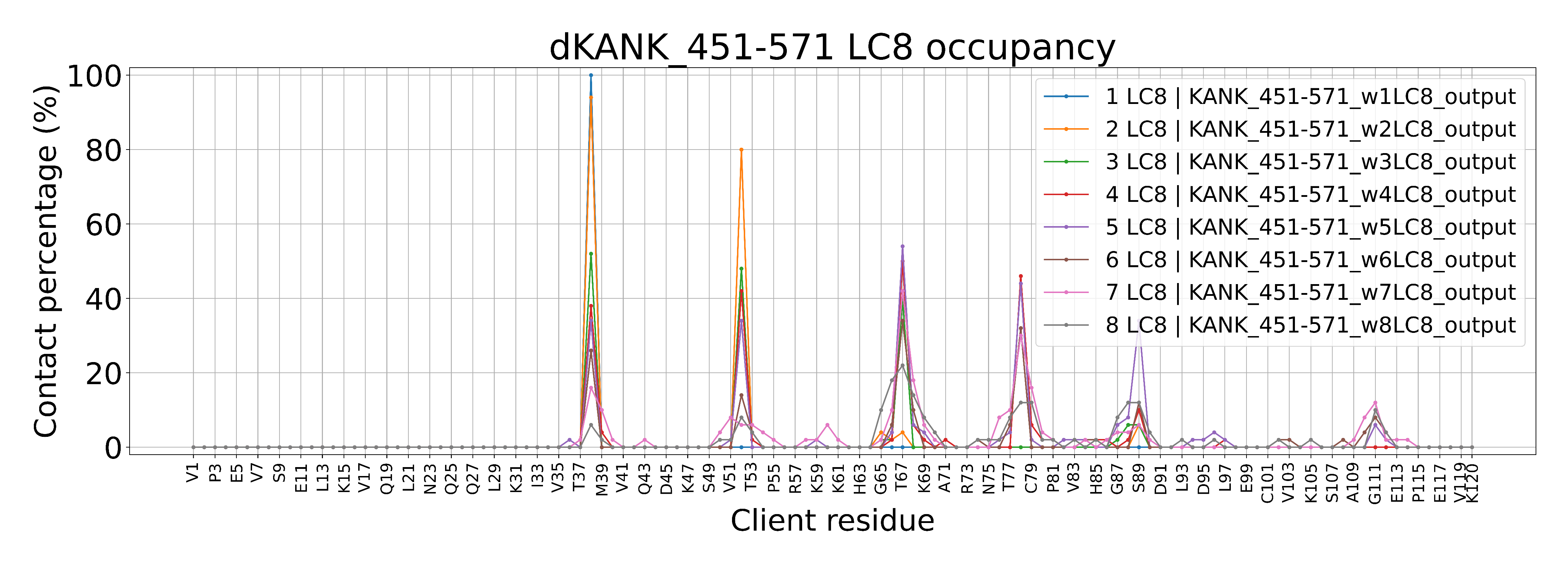
**Supplemental Figure 21.** LC8 occupancy across the AlphaFold titration of dKANK residues 451–571. The plot shows the percentage of predicted structures at each titration point in which each dKANK residue is within 5 Å of G63 of any LC8. Several positions show repeated LC8 occupancy across different titration points. This construct lies within the dKANK region that the manuscript predicts to form predominantly homogeneous ensembles with LC8

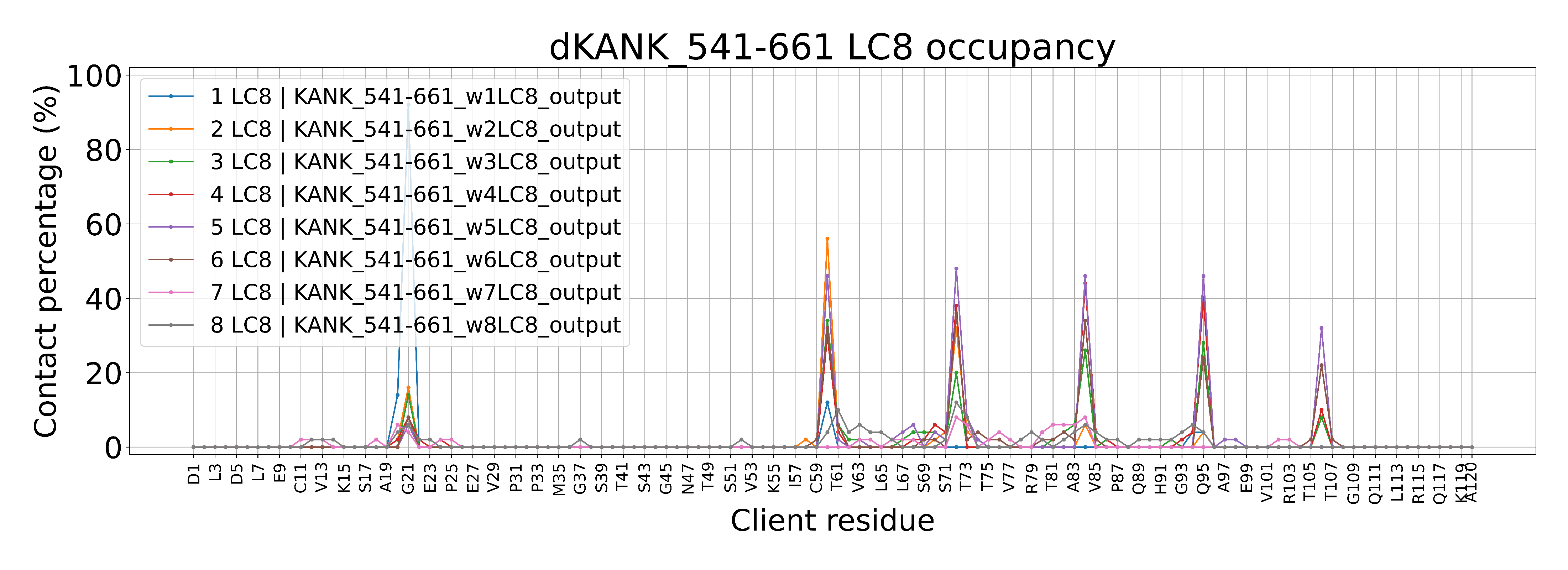
**Supplemental Figure 22.** LC8 occupancy across the AlphaFold titration of dKANK residues 541–661. The plot shows the percentage of predicted structures at each titration point in which each dKANK residue is within 5 Å of G63 of any LC8. Several positions show repeated LC8 occupancy as the number of LC8 dimers increases. This region falls largely within the part of dKANK that is predicted to form homogeneous ensembles with LC8.

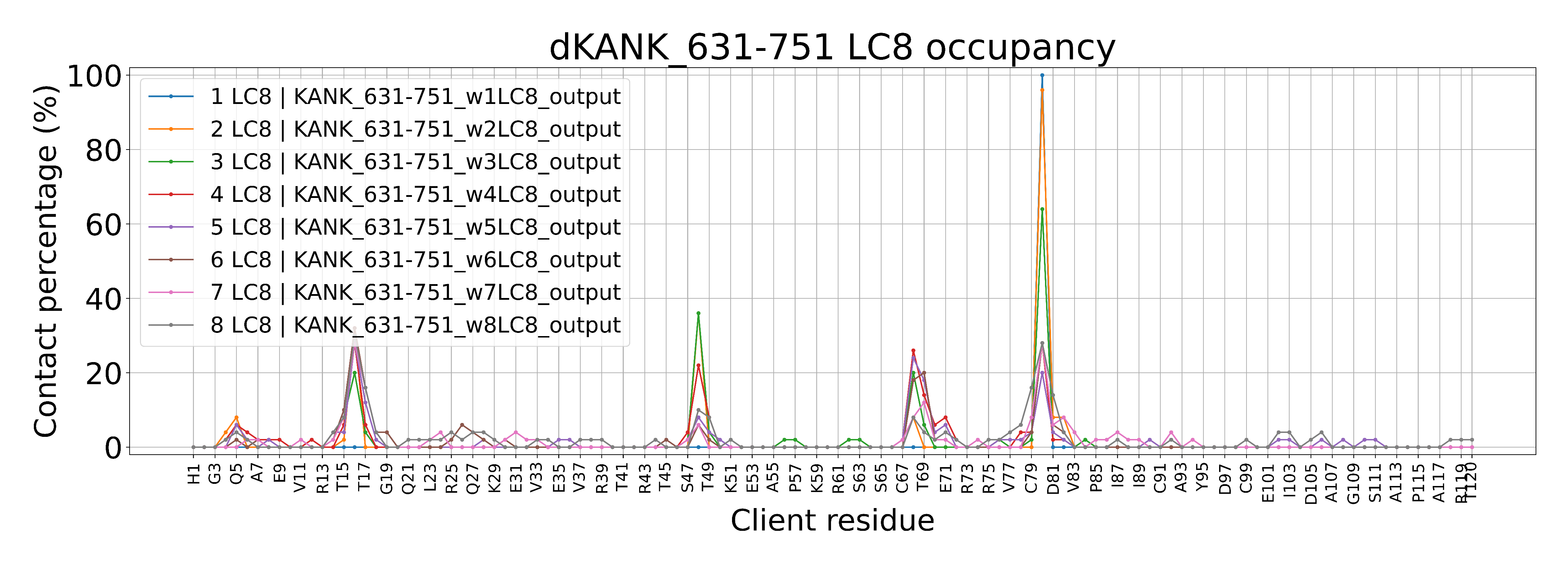
**Supplemental Figure 23.** LC8 occupancy across the AlphaFold titration of dKANK residues 631–751. The plot shows the percentage of predicted structures at each titration point in which each dKANK residue is within 5 Å of G63 of any LC8. Several positions show repeated LC8 occupancy, including one position with particularly high contact frequency at the earlier titration points. This construct overlaps the dKANK region predicted to behave homogeneously, while extending into a region where the manuscript suggests LC8 behavior may become more variable.

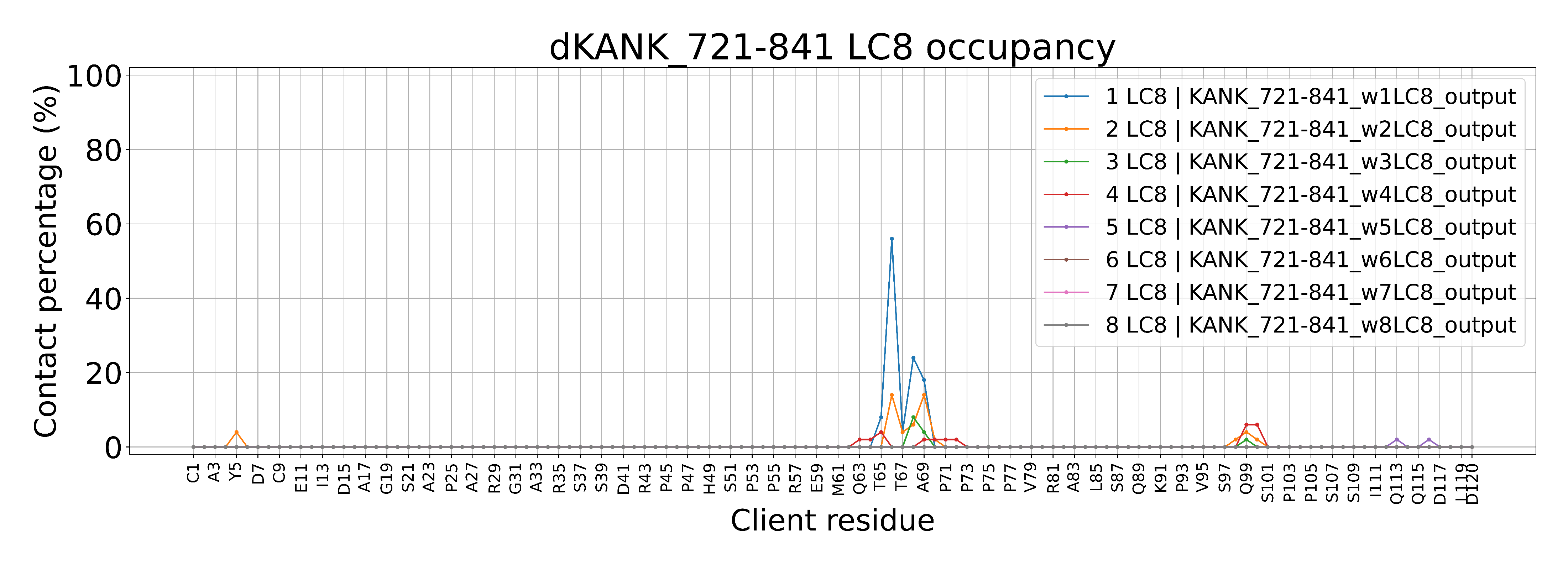
**Supplemental Figure 24.** LC8 occupancy across the AlphaFold titration of dKANK residues 721–841. The plot shows the percentage of predicted structures at each titration point in which each dKANK residue is within 5 Å of G63 of any LC8. LC8 occupancy is concentrated at only a few positions and is strongest at the earlier titration points. This region lies outside the main dKANK region predicted to form homogeneous LC8 complexes, where LC8 binding may instead be more heterogeneous or occur at fewer positions.

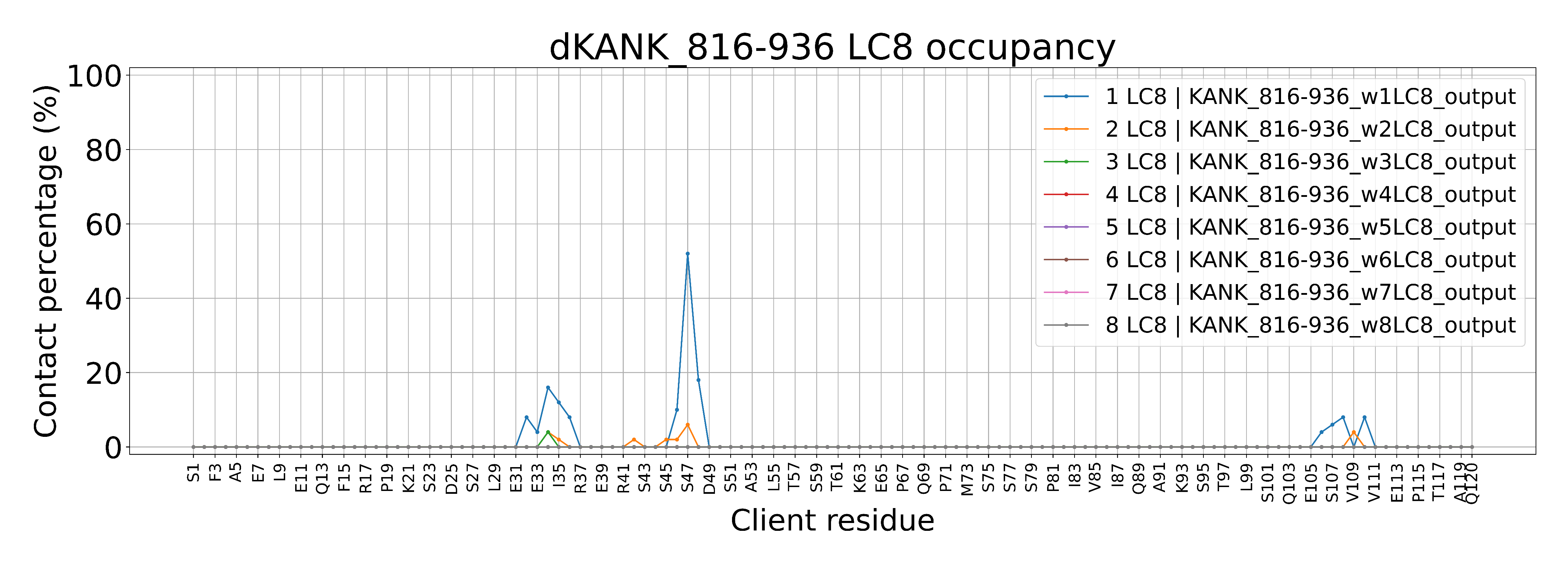
**Supplemental Figure 25.** LC8 occupancy across the AlphaFold titration of dKANK residues 816–936. The plot shows the percentage of predicted structures at each titration point in which each dKANK residue is within 5 Å of G63 of any LC8. Most of the sequence shows little or no LC8 occupancy, and the main contacts are seen primarily at the earliest titration points. This is consistent with the manuscript suggestion that LC8 binding outside the main homogeneous dKANK region may be limited or more heterogeneous.

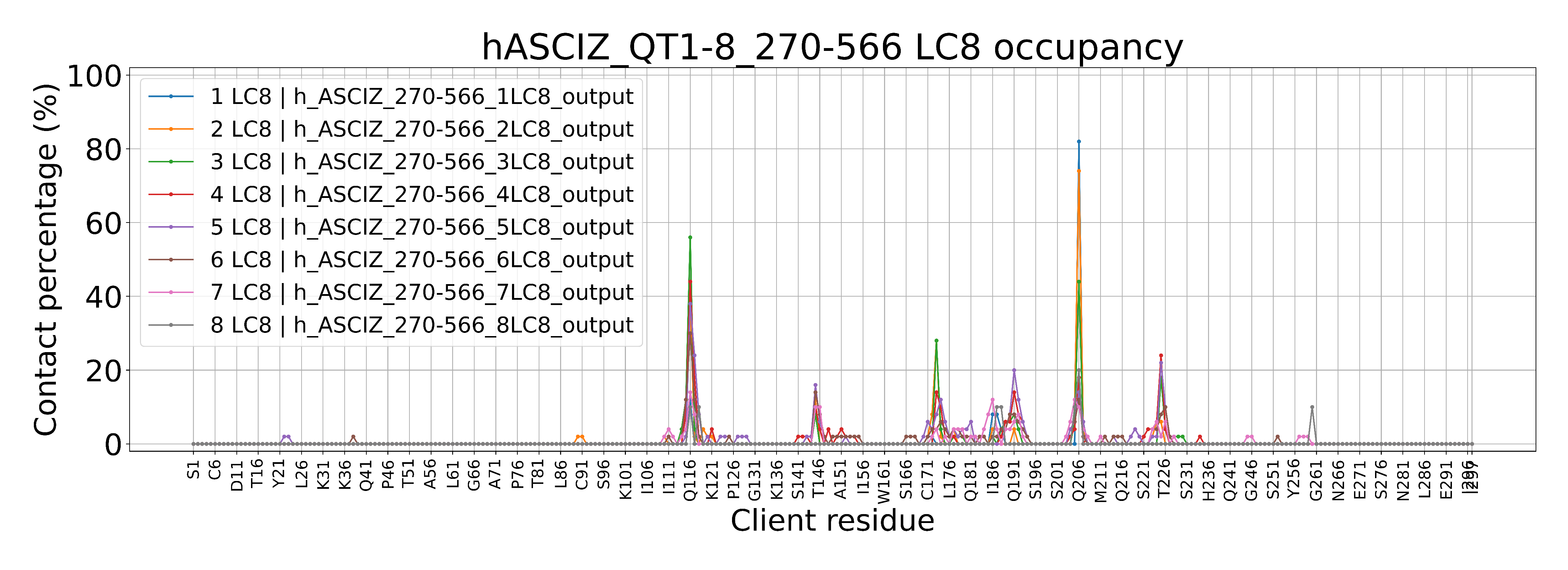
**Supplemental Figure 26.** LC8 occupancy across the AlphaFold titration of the human ASCIZ QT1–8 region, residues 270–566. The plot shows the percentage of predicted structures at each titration point in which each hASCIZ residue is within 5 Å of G63 of any LC8. LC8 is repeatedly placed at several positions, but the contact frequency varies across the different titration points. This variable LC8 placement is consistent with the generally heterogeneous binding behavior predicted for hASCIZ.

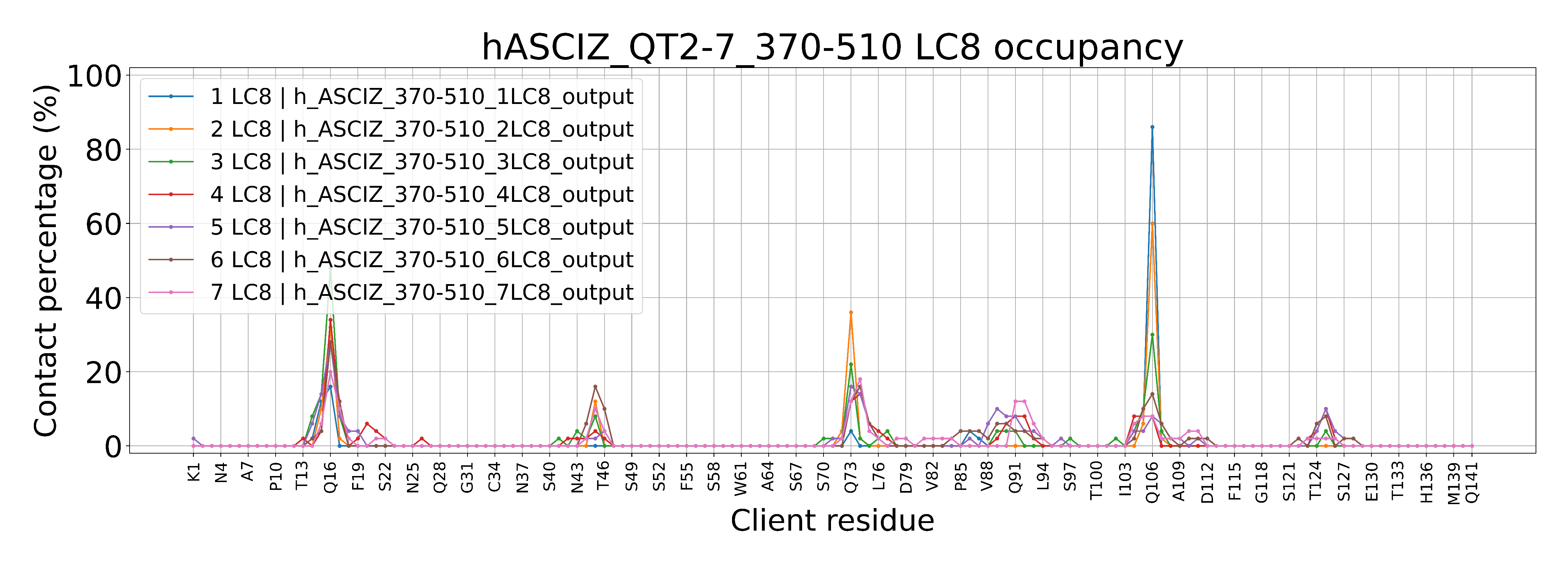
**Supplemental Figure 27.** LC8 occupancy across the AlphaFold titration of the human ASCIZ QT2–7 region, residues 370–510. The plot shows the percentage of predicted structures at each titration point in which each hASCIZ residue is within 5 Å of G63 of any LC8. Several positions show repeated LC8 occupancy, but the amount of occupancy changes as additional LC8 dimers are added. This pattern is consistent with the generally heterogeneous behavior predicted for hASCIZ.

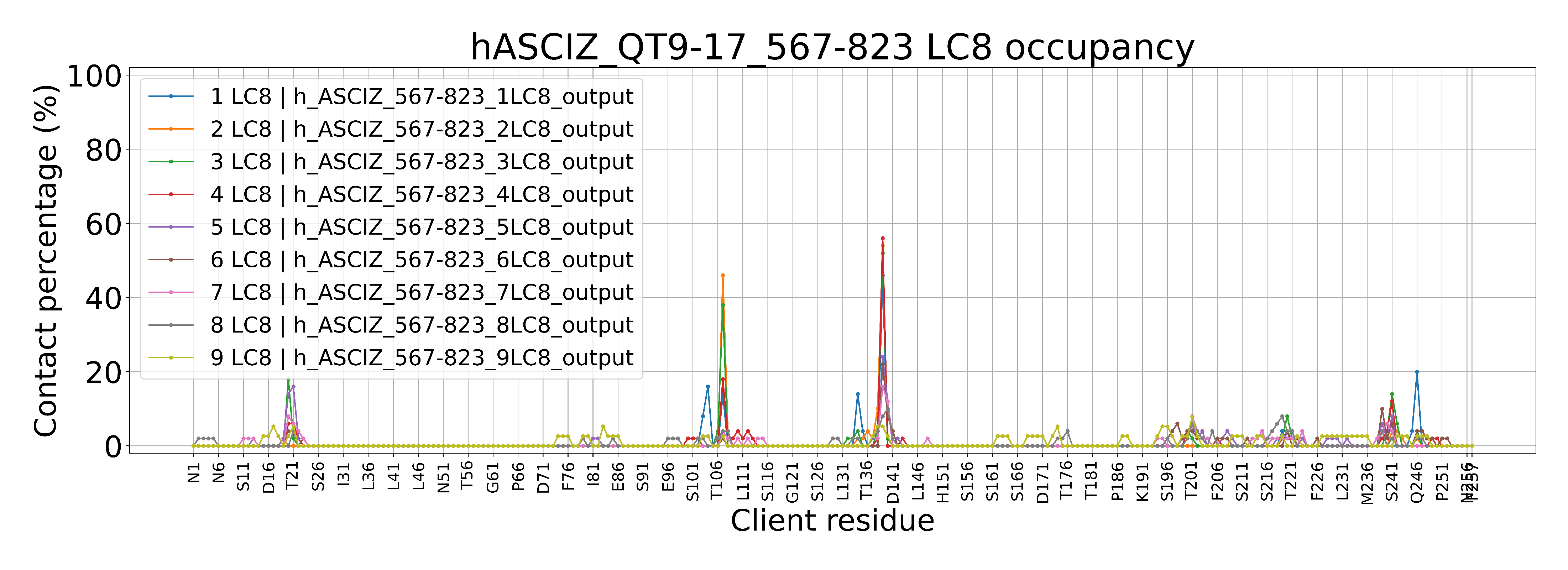
**Supplemental Figure 28.** LC8 occupancy across the AlphaFold titration of the human ASCIZ QT9–17 region, residues 567–823. The plot shows the percentage of predicted structures at each titration point in which each hASCIZ residue is within 5 Å of G63 of any LC8. LC8 is repeatedly placed at several positions, but occupancy differs between titration points and is low across much of the sequence. This variable pattern is consistent with the generally heterogeneous binding behavior predicted for hASCIZ.

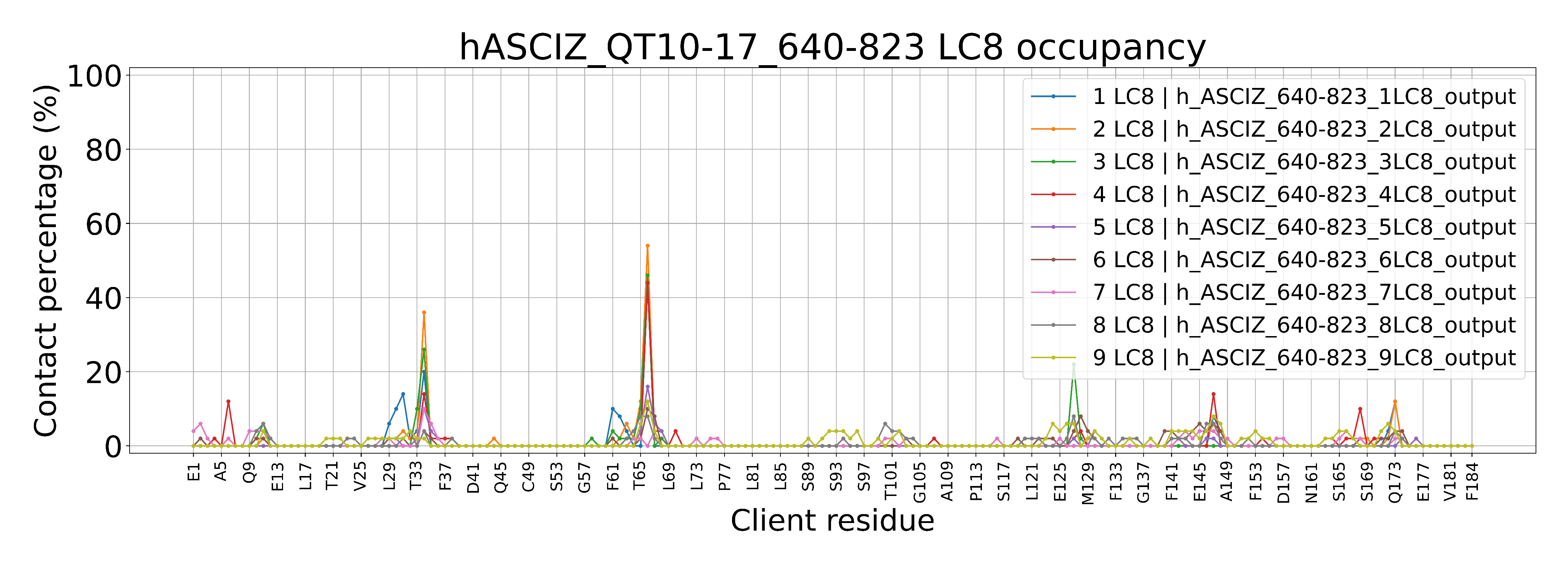
**Supplemental Figure 29.** LC8 occupancy across the AlphaFold titration of the human ASCIZ QT10–17 region, residues 640–823. The plot shows the percentage of predicted structures at each titration point in which each hASCIZ residue is within 5 Å of G63 of any LC8. Several positions show repeated LC8 occupancy, although the contact frequency varies across the titration. The overall pattern is consistent with the heterogeneous behavior predicted for much of hASCIZ. It is showed that hASCIZ is generally predicted to bind heterogeneously but also identifies particular subregions that behave differently.

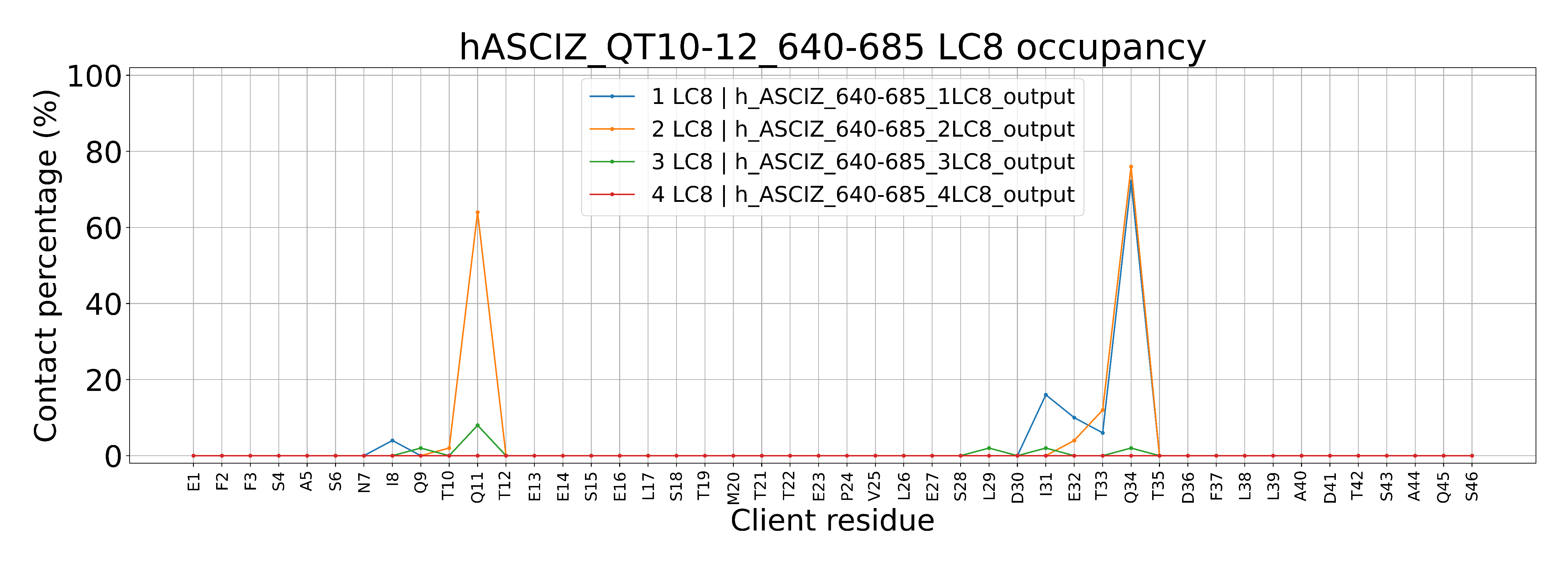
**Supplemental Figure 30.** LC8 occupancy across the AlphaFold titration of the human ASCIZ QT10–12 region, residues 640–685. The plot shows the percentage of predicted structures at each titration point in which each hASCIZ residue is within 5 Å of G63 of any LC8. LC8 is repeatedly placed at a small number of specific positions, with high contact frequencies at the main peaks. This QT10–12 region is predicted in the manuscript to form a more homogeneous LC8 ensemble, but with only two binding sites.

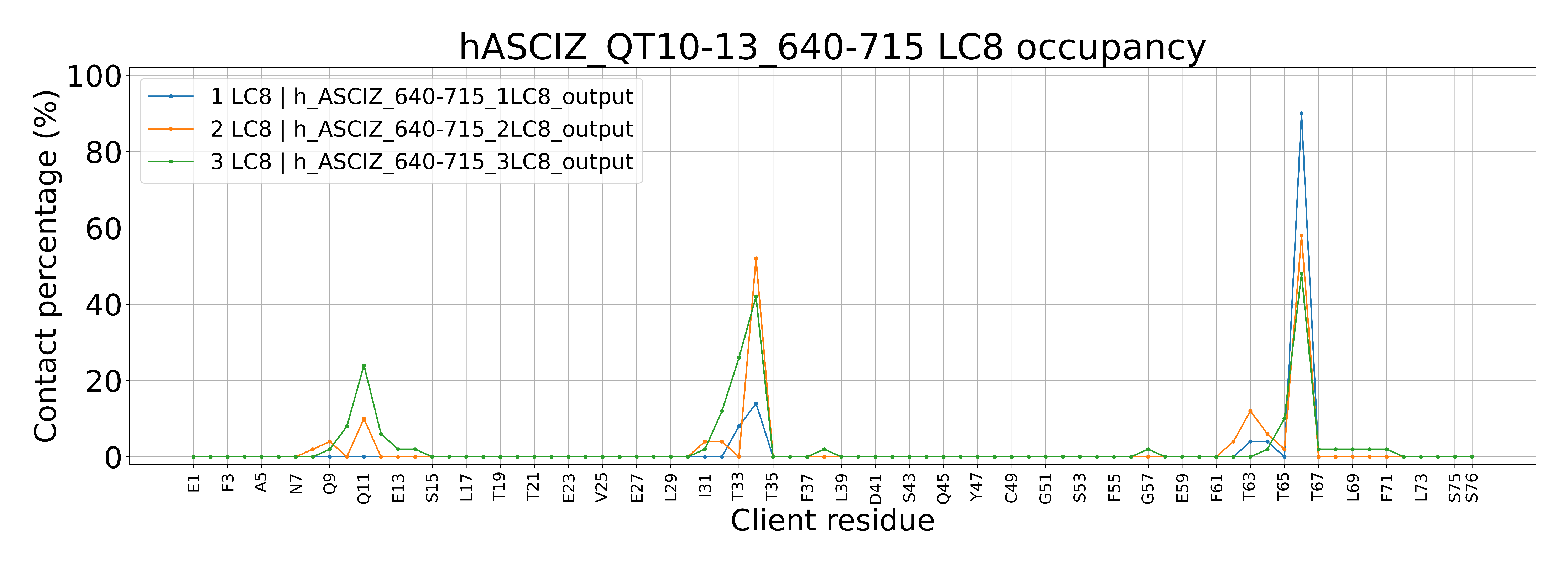
**Supplemental Figure 31.** LC8 occupancy across the AlphaFold titration of the human ASCIZ QT10–13 region, residues 640–715. The plot shows the percentage of predicted structures at each titration point in which each hASCIZ residue is within 5 Å of G63 of any LC8. Several specific positions show strong and repeated LC8 occupancy across the titration. This QT10–13 region is predicted in the manuscript to show homogeneous LC8-binding behavior, but with only three binding sites.

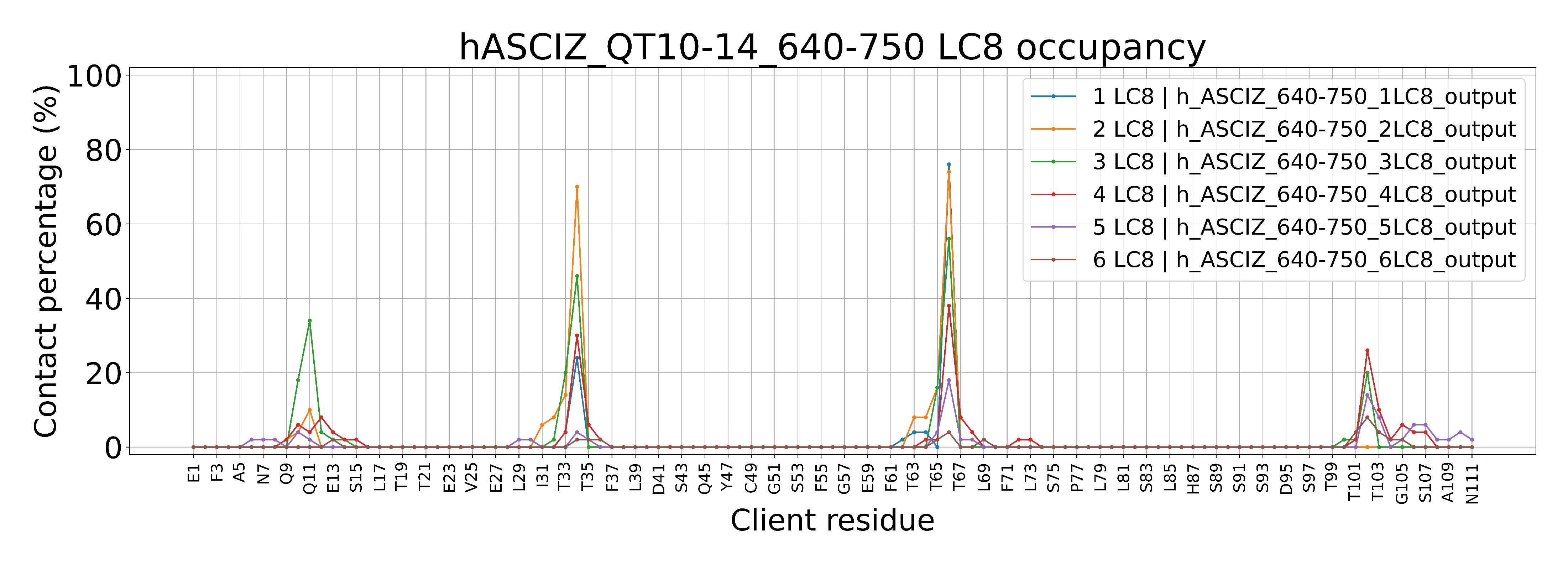
**Supplemental Figure 32.** LC8 occupancy across the AlphaFold titration of the human ASCIZ QT10–14 region, residues 640–750. The plot shows the percentage of predicted structures at each titration point in which each hASCIZ residue is within 5 Å of G63 of any LC8. Several positions show repeated LC8 occupancy, but the contact frequencies vary between titration points. The manuscript describes this QT10–14 region as showing behavior between homogeneous and heterogeneous binding.

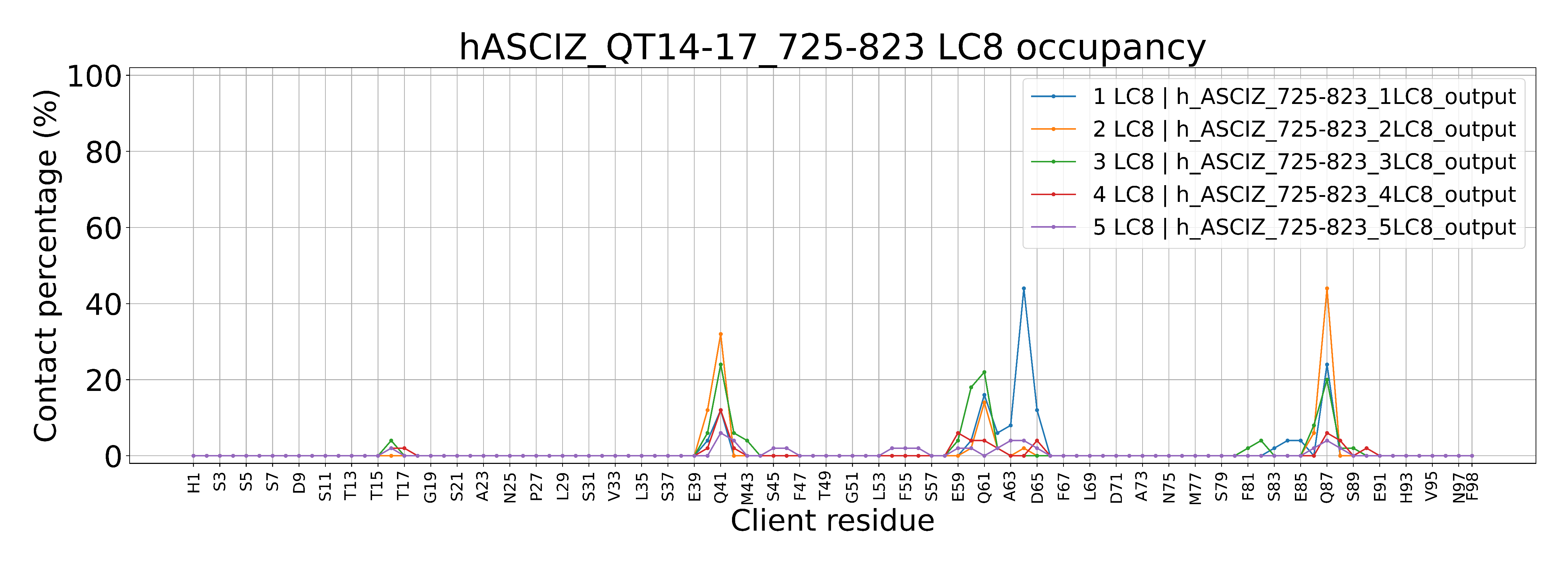
**Supplemental Figure 33.** LC8 occupancy across the AlphaFold titration of the human ASCIZ QT14–17 region, residues 725–823. The plot shows the percentage of predicted structures at each titration point in which each hASCIZ residue is within 5 Å of G63 of any LC8. LC8 is repeatedly placed at several positions, but the contact frequencies differ substantially between titration points. This variable LC8 placement is consistent with the generally heterogeneous behavior predicted for hASCIZ.

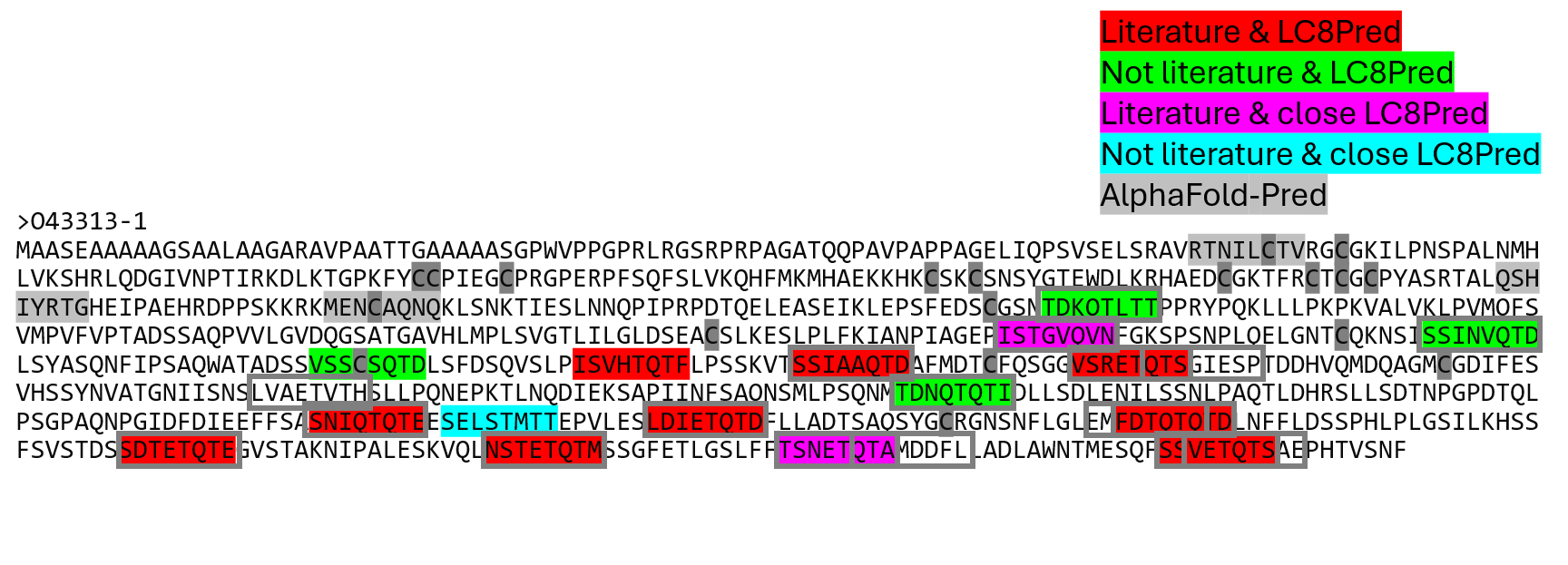
**Supplemental Figure 34.** Reported and predicted sites of LC8 binding in human ASCIZ, by LC8Pred and AlphaFold, amounting to a total of 17 non-overlapping sites outside of the zinc-finger region. The TDKQTLTT motif predicted by LC8Pred and AlphaFold, and the SELSTMTT motif closely predicted by LC8Pred are not found by the various AlphaFold titrations run with ASCIZ in this work.
